# EEG and fMRI reveal convergent neural signatures of motor fatigue within and across contractions

**DOI:** 10.64898/2026.12.14.773879

**Authors:** Pierre-Marie Matta, Robin Baurès, Alexandre Zénon, Julien Duclay, Stein Silva, Leila Reddy, Andrea Alamia

## Abstract

Motor fatigue involves progressive neural adaptations that support continued force production, yet how these are expressed across neuroimaging modalities remains poorly understood. In particular, increased sensorimotor activation in fMRI studies contrasts with increased sensorimotor beta-band power in EEG studies, challenging the conventional association of beta activity with reduced cortical engagement. Whether this discrepancy reflects modality-specific sensitivities or differences in experimental paradigms remains unclear. Here, we combined fMRI (n = 26) and EEG (n = 32) during the same fatigue protocol (100 isometric wrist flexions at 20% maximal voluntary force) to investigate neural dynamics both within and across contractions. Importantly, we further related these changes to individual reductions in maximal voluntary force and increases in perceived effort. Our findings reveal convergent EEG and fMRI changes during force maintenance, with increasing sensorimotor recruitment accompanied by greater beta desynchronization as fatigue develops. Similar patterns emerged within individual contractions, alongside distinct adaptations across initiation, maintenance, and release. Importantly, medial cingulate activity tracked reductions in maximal voluntary force, whereas sensorimotor beta desynchronization tracked increases in perceived effort, suggesting distinct neural correlates of physiological and subjective fatigue. Together, these findings challenge the assumption that increased beta activity necessarily reflects reduced cortical engagement and highlight the importance of considering both within-contraction dynamics and cumulative fatigue to understand the neural adaptations that support prolonged motor performance.

**Significance statement:** How does the brain sustain repeated muscular effort when fatigue rises? Using fMRI and EEG, we show that the neural response to fatigue unfolds through distinct mechanisms within and across repeated contractions. Critically, its neural impact differs across contraction phases – reducing recruitment during force initiation while progressively amplifying it during force maintenance as the task progresses. The medial cingulate cortex emerged as selectively sensitive to the degree of neuromuscular fatigue, while EEG oscillations over the sensorimotor cortex specifically tracked perceived effort. Finally, brain activity measured by fMRI and EEG revealed convergent underlying neural changes, providing new insights into a longstanding discrepancy between the two imaging modalities in the motor fatigue literature.

## Introduction

Sustaining physical effort over prolonged periods is a fundamental requirement of many everyday activities, during which fatigue progressively develops. Motor task-induced fatigue – defined as a decline in motor performance and an increase in perceived motor fatigue (Behrens et al., 2023) – arises from the interaction between peripheral physiological changes and central neural processes (Enoka & Duchateau, 2008; Gandevia, 2001). As fatigue develops during submaximal contractions, the central nervous system adapts motor commands to sustain force output, resulting in increased neural drive and greater perceived effort (Behrens et al., 2023; Taylor et al., 2016). Both fMRI and EEG studies have investigated brain activity during fatiguing motor tasks, yet integrating their findings remains challenging. On the one hand, fMRI studies consistently report widespread increases in activation across motor regions as fatigue develops. These increases are generally interpreted as reflecting the growing neural demand required to sustain force as muscle fatigue rises (Benwell et al., 2007a; Liu et al., 2003; van Duinen et al., 2007). On the other hand, most EEG studies show an increase in beta-band power activity (13–30 Hz) over sensorimotor cortices during fatiguing contractions (Bailey et al., 2008; Ciria et al., 2018; Enders et al., 2016; Kubitz & Mott, 1996; Lin et al., 2021; Suviseshamuthu et al., 2021; Yang et al., 2009). Such an increase in beta-band activity contrasts with the traditional association of beta oscillations with reduced excitability and motor idling states (Barone & Rossiter, 2021; Engel & Fries, 2010; Kilavik et al., 2013; Pfurtscheller et al., 1996). Moreover, the typical negative correlation between beta power and BOLD activity (Bedard et al., 2025; Formaggio et al., 2008; Stevenson et al., 2011; Yuan et al., 2010) further challenges the interpretation of fatigue-related increases in beta power alongside increased motor cortical activation reported in fMRI studies. One key limitation in reconciling these results is that EEG and fMRI recordings have rarely been acquired on the same fatiguing task (with the exception of Bedard et al., 2025). This limitation prevents the disentangling of genuine modality-specific differences from confounds introduced by variations in task design, force level, or fatigue protocol. Furthermore, few studies have explicitly related fatigue-induced brain activity to individualized behavioral markers such as reductions in maximal voluntary force or increases in perceived effort (Berchicci et al., 2013; de Morree et al., 2012; Müller et al., 2021; Post et al., 2009; Slobounov et al., 2004). This limits the ability to resolve fatigue-related neural adaptations from general time-on-task effects, and to determine whether they reflect the physiological development of fatigue, its subjective experience, or both.

In this study, we address these limitations by investigating the dynamic neural correlates of motor fatigue using both EEG and fMRI during a prolonged task that involves repeated sustained isometric contractions at a constant submaximal force level. Two distinct sets of participants performed 100 wrist flexions at 20% of their maximal voluntary force while brain activity was recorded using either fMRI (n = 26) or EEG (n = 32). Importantly, the use of prolonged contractions allowed us to investigate how neural activity evolves not only across repeated efforts but also within individual contractions. These complementary timescales may reflect distinct neural processes, from ongoing adjustments during sustained force production to the cumulative effects of fatigue, potentially involving overlapping or distinct neural circuits. We further investigated whether fatigue-related changes differed across the phases of force initiation, maintenance, and release, given their distinct patterns of neural activity across motor-related brain regions (Alegre et al., 2003; Cadoret & Smith, 1997; Kuhtz-Buschbeck et al., 2001; Peng & Wang, 2024; Toma et al., 1999; Toxopeus et al., 2007; Yang et al., 2011). Finally, we related neural activity to reductions in maximal voluntary force and increases in perceived effort to assess the functional significance of these neural adaptations.

## Results

### Design Summary

Two distinct groups of participants performed 100 repeated isometric flexions of the right wrist at 20% of their maximal voluntary force (Fig. 1A), while brain activity was recorded using either fMRI (N = 26) or EEG (N = 32). Each contraction lasted 16 s and was separated by an 8 s rest period. Brain activity was analyzed across trial-specific contraction phases derived from force signal initiation, two equal-duration maintenance phases (early and late), and release (Fig. 1B), and tracked over the course of the task as fatigue developed. Neuromuscular fatigue was quantified by pre-to-post changes in maximal voluntary force (MVF), and perceived effort was recorded via Rating of Perceived Exertion (RPE) ratings every 10 contractions.

**Figure 1:**
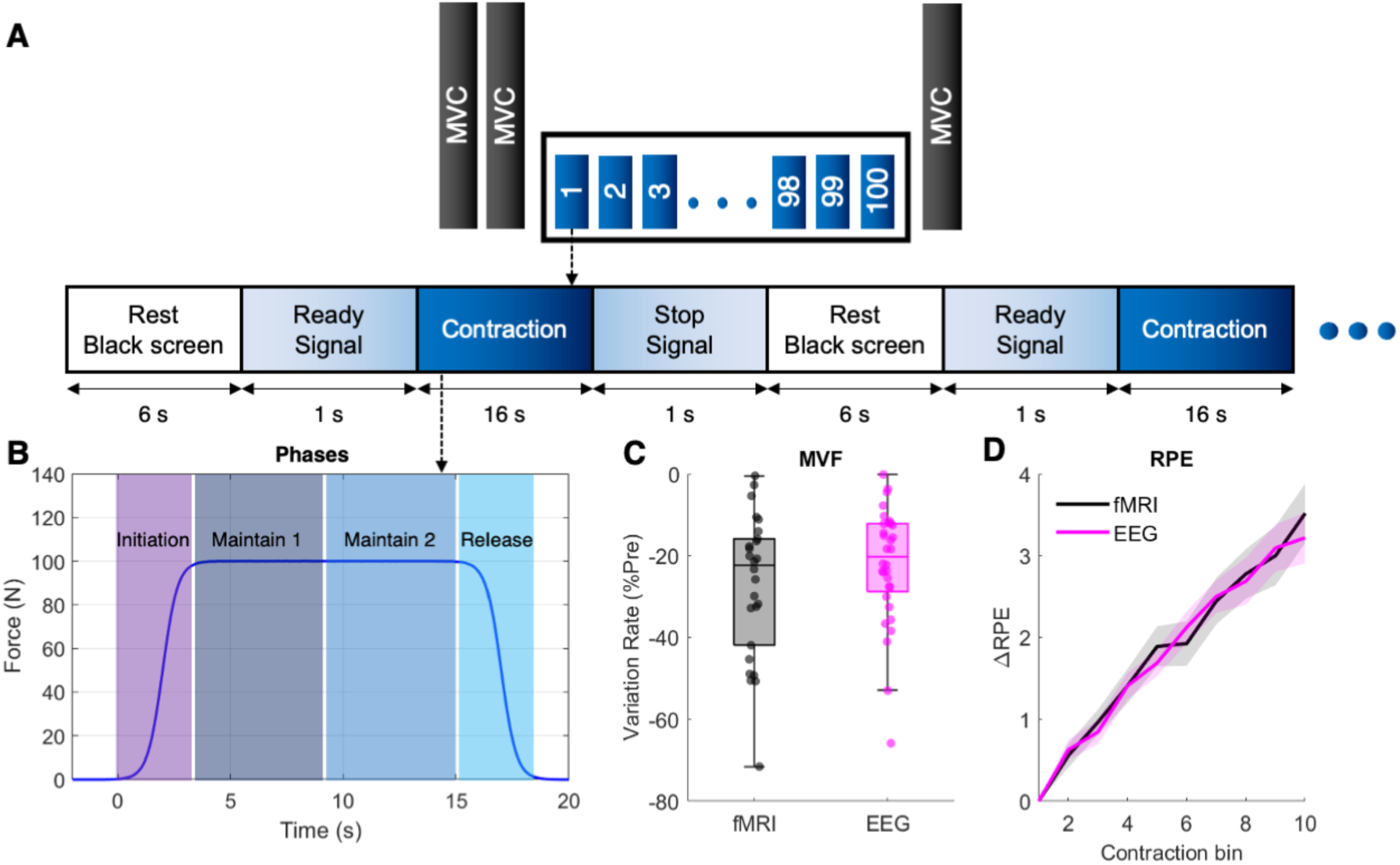
Experimental design and behavioral measures. A. Participants performed 100 repeated 16-s isometric wrist flexions at 20% of Maximal Voluntary Force (MVF), separated by fixed 8-s rest periods. Before and after the task, Maximal Voluntary Contractions (MVC, ∼3 s) were performed to assess fatigue induced by the 100 contractions. B. Force trace illustrating the four contraction phases used for neural analyses: initiation, early maintenance (Maintain 1), late maintenance (Maintain 2), and release (see Methods for details on phase definition). C. Pre-to-post change in MVF in the fMRI and EEG experiments. Boxplots show the median and interquartile range, with whiskers extending to 1.5 × the interquartile range and individual participants shown as points. D. Mean Rating of Perceived Exertion (RPE) across the 10 contraction bins for the fMRI and EEG experiments. Shaded areas indicate the standard error of the mean.

### Behavioral results

Both experiments induced significant neuromuscular fatigue, as evidenced by pre-to-post reductions in MVF in the fMRI experiment (−27.3 ± 17.6%, t(25) = 6.78, p < 0.001) and in the EEG experiment (−22.3 ± 14.3%, t(31) = 11.24, p < 0.001) (Fig. 1C). In the fMRI experiment, MVF was also assessed at mid-task, revealing that most of the neuromuscular fatigue had accumulated during the first half of the task (pre-to-mid MVF reduction: −21.2 ± 14.8%, t(25) = 7.27, p < 0.001). Perceived effort increased across contractions in both experiments, with significant positive slopes across bins in the fMRI (slope = 0.38 ± 0.20, t(25) = 9.88, p < 0.001) and EEG (slope = 0.36 ± 0.22, t(31) = 9.37, p < 0.001) experiments (Fig. 1D). Finally, the two experiments did not differ significantly in their pre-to-post MVF reduction (t(56) = 1.19, p = 0.241, BF = 0.14), nor in the slopes of perceived effort across contractions (t(56) = 0.46, p = 0.649, BF = 0.29), supporting subsequent comparisons between the fMRI and EEG datasets.

### Neural correlates of fatigue across contractions

Before examining fatigue-related neural changes, we characterized the neural activity associated with force production (Supplementary Results; Figures S1–S4; Tables S1–S3). fMRI revealed robust sensorimotor activation associated with force changes, predominantly during contraction initiation and release, but no significant activation during either maintenance phase relative to rest. Similarly, EEG revealed more pronounced beta desynchronization during initiation and release, although this activity remained sustained throughout force maintenance. Overall, motor activity in both EEG and fMRI was more strongly associated with the magnitude of force changes (|dF/dt|) than with force amplitude itself.

We next examined how neural activity evolved across contractions for each phase. In the fMRI data, phase-specific ANOVAs were performed with contraction bin as a fixed factor (10 bins of 10 contractions each; Fig. 2A), followed by linear trend analyses conducted separately for the first (bins 1–5) and second (bins 6–10) halves of the task (Supplementary Tables S4– S6) thereby separating the periods before and after the brief mid-task pause. During the initiation phase, we observed significant negative slopes corresponding to decreased activity in the first half across the bilateral premotor cortex, SMA, anterior insula, and posterior MCC. During the second half, negative slopes persisted in a more restricted set of regions, including the bilateral premotor cortices, the right anterior insula, and the right thalamus (Fig. 2B, Supplementary Figure S5). This decreasing activation contrasts with the increased sensorimotor activation commonly reported during physical fatigue (Liu et al., 2003; van Duinen et al., 2007), suggesting that fatigue-related changes in BOLD activity depend on the phase of force production. This decrease may relate to the reduction in maximum |dF/dt| during initiation across contractions (slope across contractions 2–100 = −0.0274 ± 0.0131, t(25) = 2.09, p = .047), as initiation-related activation was positively correlated with maximum |dF/dt| (Supplementary Figure S4).

**Figure 2.**
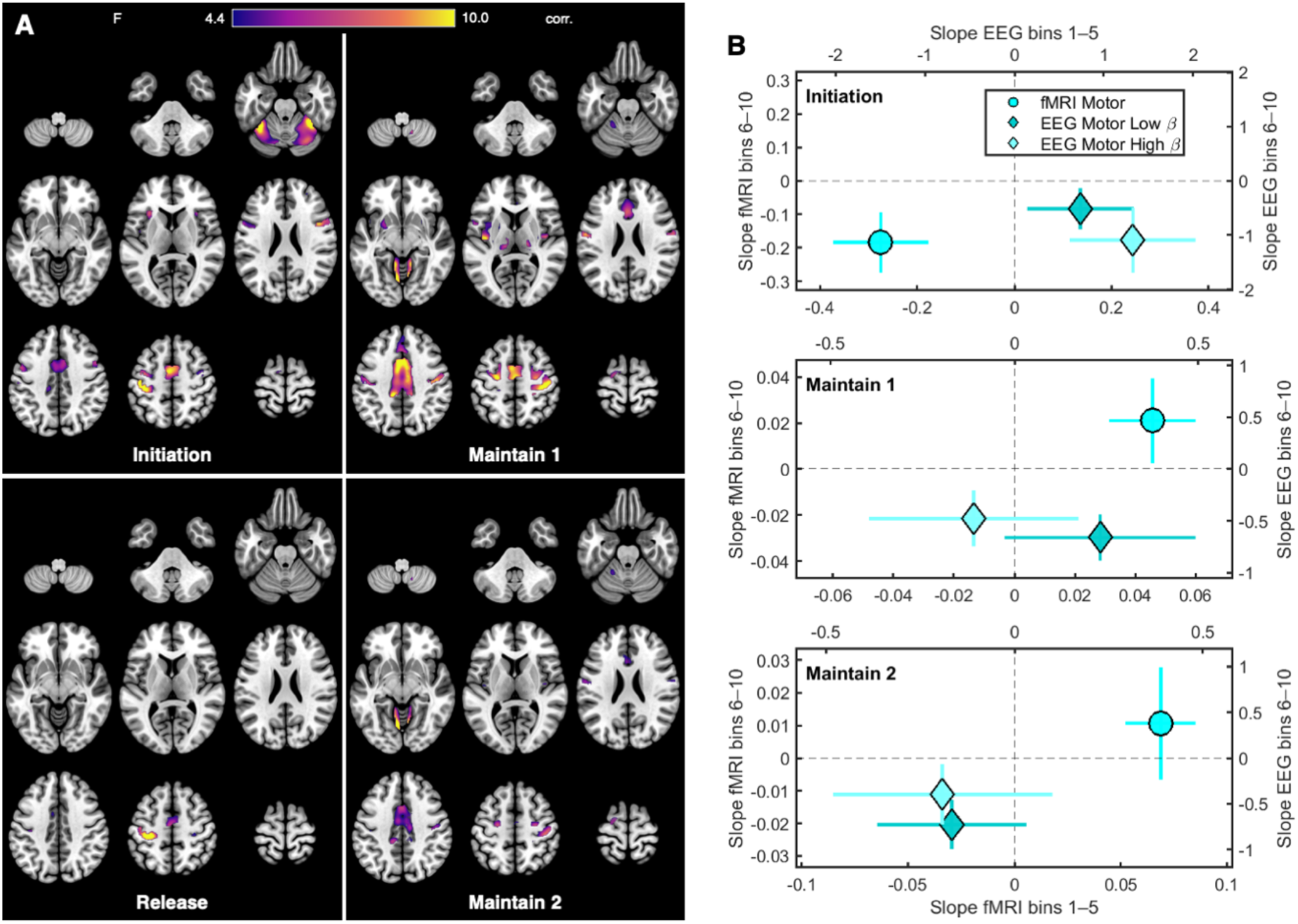
Neural activity across repeated contractions. A. fMRI regions showing significant changes across the 100 contractions during initiation (top left), early maintenance (top right), release (bottom left), and late maintenance (bottom right). Statistical maps are FWE-corrected at p < 0.05 separately for each phase. B. Linear slopes in fMRI activation and EEG beta power computed separately over the first (bins 1–5) and second (bins 6–10) halves of the task. For fMRI, linear slopes were computed for regions showing a significant effect in the ANOVA (panel A; see Methods for details), and only regions with at least one slope significantly different from zero were retained. For visualization, slopes were averaged across the retained motor regions. For EEG, beta power was averaged across the motor electrode cluster (C3, C1, CP1, and CP3), and slopes were computed directly from the resulting cluster-level signal. Axes are scaled independently for fMRI (lower and left axes) and EEG (upper and right axes). Error bars indicate the standard error of the mean (SEM) across participants. For fMRI, slope p-values were not further corrected for multiple comparisons, as analyses were restricted to regions identified from FWE-corrected statistical maps. EEG slope p-values were FDR-corrected separately for each contraction phase across the two frequency bands and two electrode clusters (motor and frontal); only the motor cluster is shown here, with the frontal cluster presented in the Supplementary Figure S5.

Both maintenance phases revealed positive slopes across multiple brain regions in the first half of the task. This observation is consistent with previous fMRI studies reporting increased sensorimotor activation during physical fatigue (Benwell et al., 2007a; Liu et al., 2003; van Duinen et al., 2007). It likely reflects the growing central motor command required to compensate for declining peripheral capacity and sustain constant force output as neuromuscular fatigue accumulates over the first half of the task. Specifically, significant increases were observed throughout the sensorimotor system during early maintenance, as well as in several regions implicated in motivation and effort-related processing, including the bilateral MCC, rostral ACC, vmPFC, nucleus accumbens, striatum, globus pallidus, and thalamus. No significant linear trends were observed during the second half. During late maintenance, the sensorimotor pattern was preserved while the activity in motivation-related regions partially receded – basal ganglia, thalamic nuclei, and vmPFC no longer showed significant changes, whereas MCC remained significant. Effects in the second half of the experiment were largely absent, with only a negative slope in a left rostroventral ACC (Fig. 2B, Supplementary Figure S5).

The release phase showed significant ANOVA effects but no significant linear trends, suggesting that changes during contraction termination were non-linear and non-monotonic. Accordingly, this phase was not included in subsequent analyses relating linear activation slopes to neuromuscular fatigue and perceived effort.

Concerning the EEG results, we examined whether beta power showed systematic changes across contractions by computing linear slopes for the first and second halves of the task for two clusters of contralateral motor electrodes (C3, C1, CP1, CP3) and frontal electrodes (F3, F4, F7, F8).

Low-beta power showed distinct temporal profiles at motor and frontal electrodes. At motor electrodes, no significant slopes were observed during the first half of initiation or either maintenance phase (all p > 0.22), whereas beta power significantly increased during release (p = 0.014). During the second half, significant decreases emerged during both maintenance phases (Maintain 1: p = 0.005; Maintain 2: p = 0.011). These decreases contrast with the increases in motor beta power commonly reported during physical fatigue (Hosang et al., 2022), but are consistent with our previous findings (Matta et al., 2025) and with the traditional interpretation of beta desynchronization as reflecting increased motor cortical activation (Barone & Rossiter, 2021; Engel & Fries, 2010; Kilavik et al., 2013). Beta power also significantly decreased during release (p = 0.008), whereas no significant change was observed during initiation (p = 0.178). At frontal electrodes, significant positive slopes were observed during the first half of initiation (p = 0.046), both maintenance phases (Maintain1: p = 0.024; Maintain2: p = 0.036), and release (p = 0.015), whereas no significant slopes were observed during the second half (all p > 0.10) (Fig. 2B). Regarding high-beta power, motor electrodes showed a significant increase during the first half of release (p = 0.009), but no significant changes during initiation or either maintenance phase (all p > 0.069). No significant slopes were observed at motor electrodes during the second half of any phase (all p > 0.07). At frontal electrodes, significant positive slopes were observed during the first half of initiation (p = 0.003), both maintenance phases (Maintain 1: p = 0.010; Maintain 2: p = 0.012), and release (p = 0.020), whereas no significant slopes were observed during the second half (all p > 0.27) (Fig. 2B).

Overall, fMRI and EEG revealed complementary changes in motor cortical activity during force maintenance, with increased BOLD activation during the first half of the task and decreased low-beta power during the second half (Fig. 3). Although emerging at different stages of fatigue accumulation, these changes are consistent with the typically inverse relationship between sensorimotor BOLD activation and beta-band power (Formaggio et al., 2008; Stevenson et al., 2011; Yuan et al., 2010), suggesting that this relationship may also characterize neural changes associated with accumulating fatigue.

**Figure 3.**
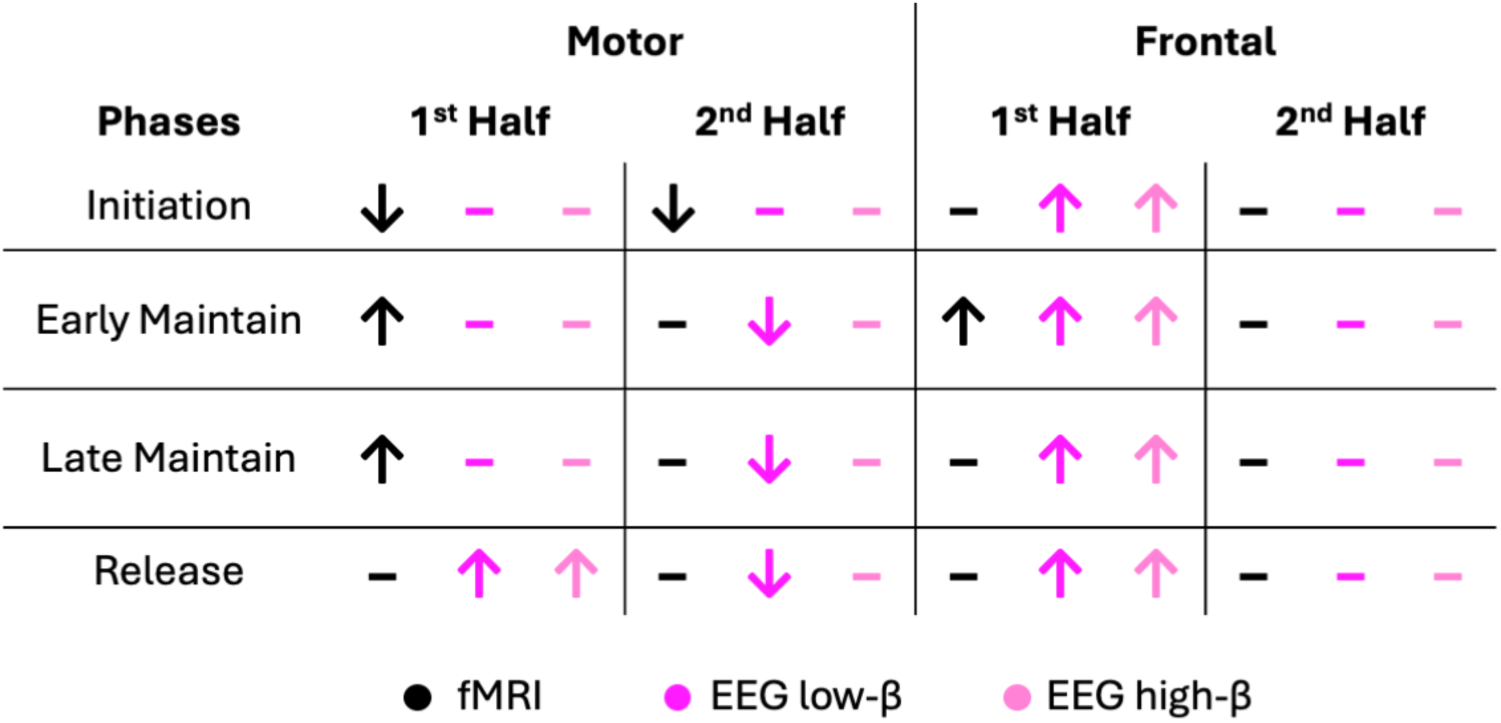
Summary of fatigue-related fMRI and EEG changes across contractions. The figure summarizes the direction of significant changes in BOLD activation (fMRI) and low- and high-beta power (EEG) across the initiation, early maintenance, late maintenance, and release phases of the contraction. Changes are shown separately for the first (contractions 1–50) and second (contractions 51–100) halves of the task. Upward and downward arrows indicate significant increases and decreases across contractions, respectively, whereas dashes indicate no significant change.

Lastly, regarding the correlation between motor and frontal areas, in fMRI data, slopes during the first half of early maintenance were positively correlated between regions (all r = 0.385–0.713, all p < 0.05, FDR-corrected), whereas in EEG data, the increase in frontal low-beta power during the first half of the task was not correlated with the decrease in motor low-beta power during the second half, during either early (r = 0.073, p = 0.690) or late maintenance (r = −0.073, p = 0.690).

### Neural correlates of fatigue within contractions

After characterizing fatigue-related neural activity across contractions, we examined fatigue-related changes within individual contractions by contrasting the first and last halves of the maintenance phase (Maintain 2 – Maintain 1; Fig. 1B) and pooling data across all 100 contractions. In this analysis, we focused on the maintenance phase because it allowed us to isolate fatigue-related neural changes during the same motor action and at a constant force level. Within our ROI mask (see Methods for detail), late compared with early maintenance revealed significant increases over a broad sensorimotor and cognitive network (FWE-corrected, p < 0.05; Fig. 4A; Supplementary Table S7), with the strongest effects in bilateral SMA and left M1, followed by bilateral S1 and premotor cortices. Additional increases were observed in the left insula, the bilateral MCC (A24cd), the left lateral prefrontal cortex (A9l), and the left striatum and globus pallidus. No regions showed greater activation during early compared to late maintenance, indicating that within-contraction fatigue is characterized exclusively by a progressive increase in activation. These findings are consistent with previous fMRI studies reporting increased sensorimotor activation during fatiguing contractions (Benwell et al., 2007a; Liu et al., 2003; van Duinen et al., 2007), extending these observations to fatigue-related changes occurring within individual contractions.

**Figure 4.**
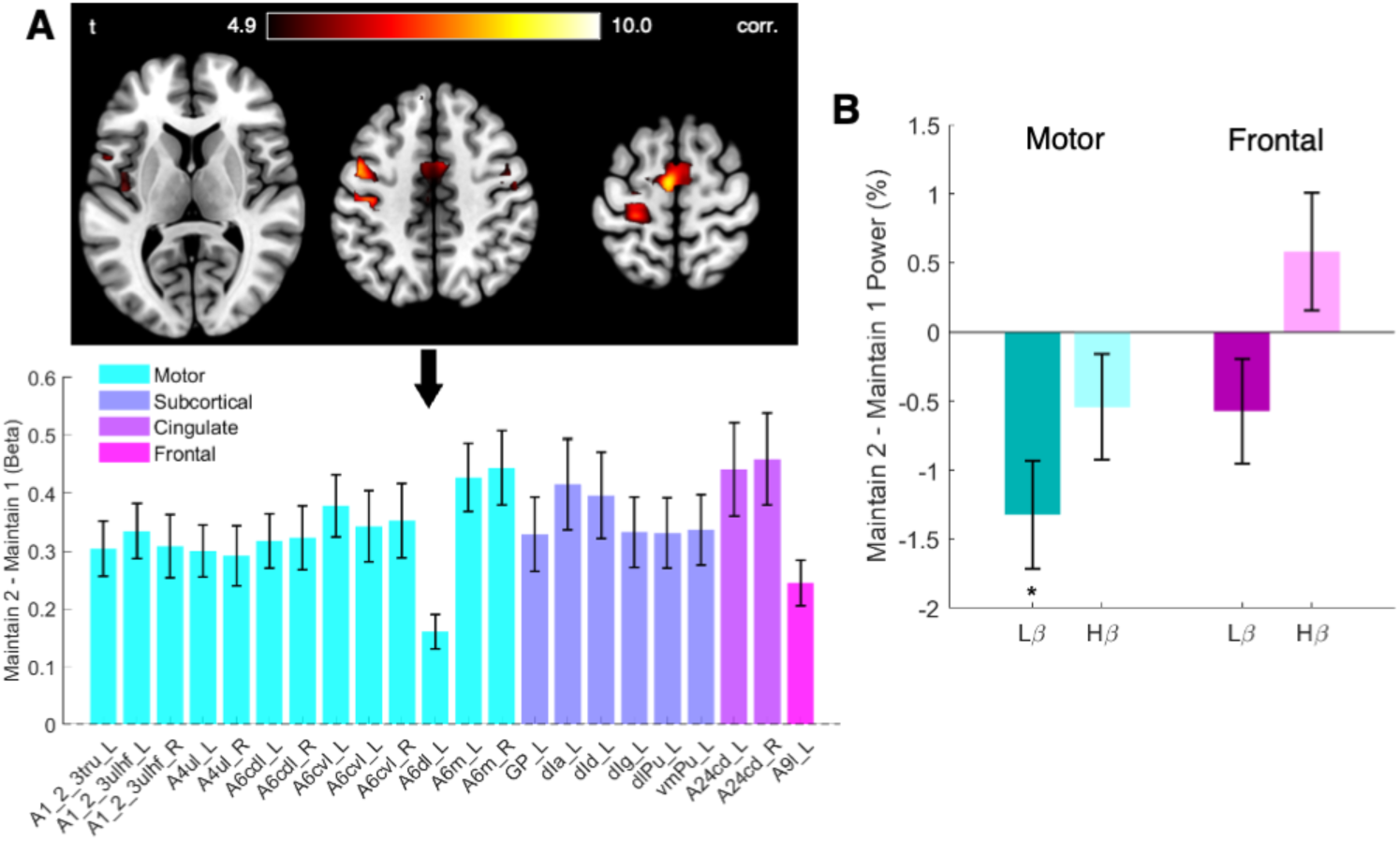
Neural activity within sustained contractions. A. The upper panel displays the fMRI contrast of late versus early force maintenance (Maintain 2 > Maintain 1), at p < 0.05, FWE-corrected. The lower panel highlights significant regions from this contrast (see Methods for details on cluster delimitation). Bars represent mean activation and error bars indicate the standard error of the mean (SEM). B. Corresponding changes in low- (Lβ) and high- (Hβ) beta power over contralateral motor and frontal electrode clusters. Bars represent mean power changes and error bars indicate SEM across participants. Asterisks denote FDR-corrected p < 0.05.

In the EEG, low-beta power at the contralateral motor electrodes (C3, C1, CP1, CP3) decreased significantly from early to late maintenance (p = 0.008, FDR-corrected), indicating progressive beta desynchronization over the sensorimotor cortex. This decrease contrasts with the increase in motor beta power commonly reported during physical fatigue (Hosang et al., 2022), but is consistent with our previous findings (Matta et al., 2025). No significant effects were observed in high-beta power or at frontal electrodes (F3, F4, F7, F8) (Fig. 4B).

Together, fMRI and EEG revealed increased BOLD activation and decreased low-beta power within individual contractions. Although the EEG findings contrast with the increases in motor beta power commonly reported during physical fatigue, both results are consistent with the typically inverse relationship between sensorimotor BOLD activation and beta-band power (Formaggio et al., 2008; Stevenson et al., 2011; Yuan et al., 2010), providing convergent evidence of increasing sensorimotor recruitment with fatigue at this timescale. Additional engagement of insular, cingulate, and striatal circuits may reflect increasing effort and interoceptive demands as the contraction progresses.

Finally, we examined whether the within-contraction neural pattern evolved over the course of the task. To this end, we computed the slope of the late-to-early maintenance difference (Maintain 2 − Maintain 1) across bins of 10 contractions for each ROI identified in the within-contraction analysis (Fig. 4A). No significant linear trajectories were observed in fMRI. In the EEG, a negative slope was observed in the low-beta range at motor electrodes during the first half of the task (mean slope = −0.32 ± 0.88, p = 0.047), indicating a slight attenuation of the within-contraction beta desynchronization gradient over the first 50 contractions. Overall, these results suggest that within-contraction neural dynamics remained largely stable across the 100 contractions.

### Behavioral correlates of fatigue-related neural changes

We then examined whether fatigue-related neural changes were associated with individual differences in neuromuscular fatigue. To this end, we correlated activation slopes across bins, separately for each phase of the contraction, with pre-to-post reductions in maximal voluntary force (MVF) (one-tailed Pearson, FDR-corrected).

In the fMRI data, no significant correlations were observed during the initiation or early maintenance phases. However, we found significant negative correlations during late maintenance across a broad sensorimotor and cingulate network, including bilateral M1, S1, premotor cortex, right cerebellar lobule VIII, and bilateral MCC (all p < 0.05, FDR corrected) (Fig. 5A). This result indicates that participants with greater MVF reductions showed greater increases over contractions in sensorimotor and midcingulate activation. This increase is consistent with a compensatory central response to accumulating peripheral fatigue and suggests a specific role for MCC in monitoring fatigue-related changes in motor state.

**Figure 5.**
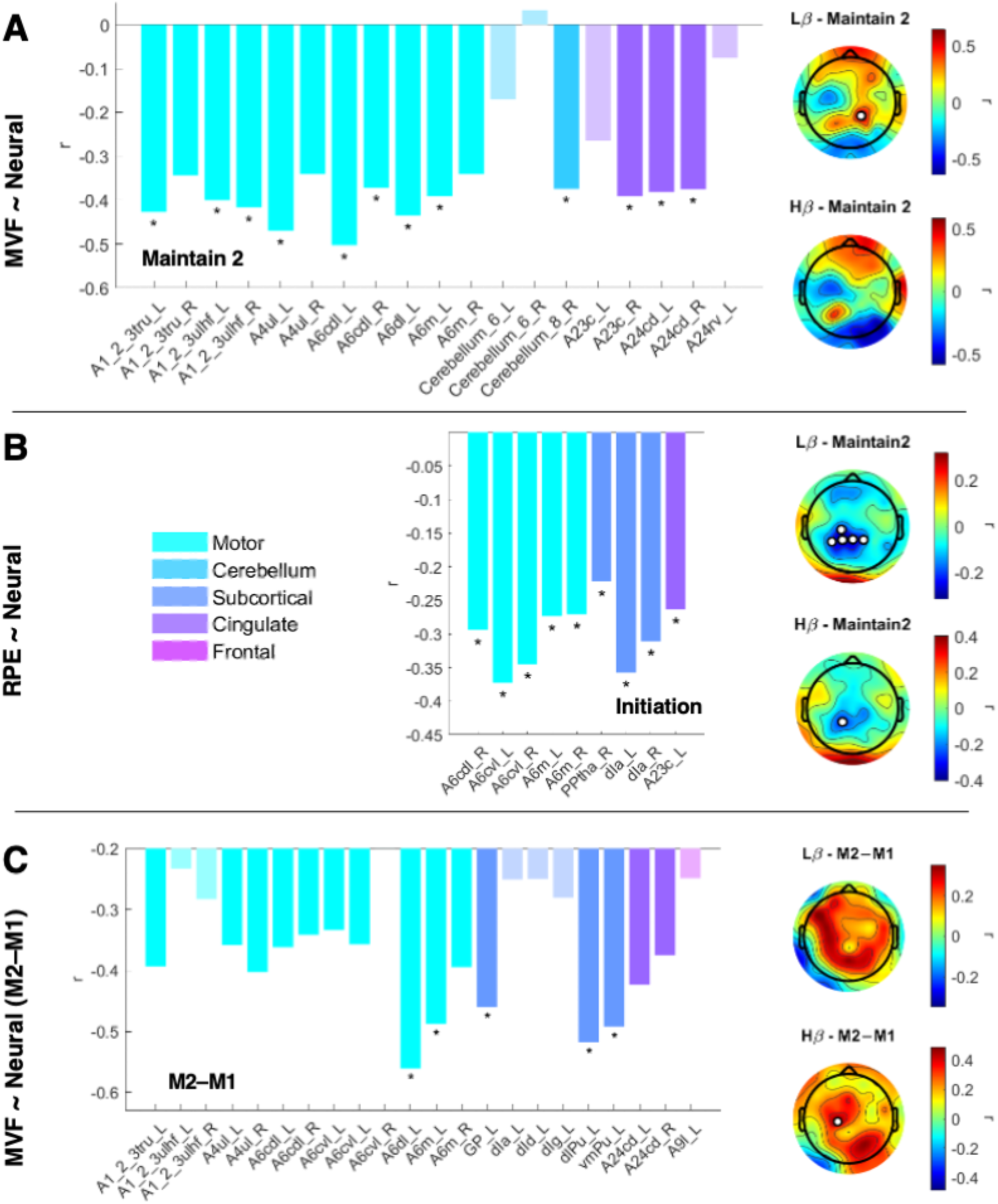
Relationships between neural activity and motor fatigue A. Relationship between neural changes across contractions during late maintenance and individual neuromuscular fatigue, indexed by pre-to-post MVF change. B. Within-subject relationship between neural activity and perceived effort (RPE). C. Relationship between within-contraction neural recruitment (Maintain 2 − Maintain 1) and individual MVF loss. For A–C, fMRI results are shown on the left and EEG results on the right. Bars show fMRI correlation coefficients, and scalp maps show EEG correlations for low-(Lβ) and high-(Hβ) beta power. For fMRI, semi-transparent bars indicate non-significant effects; opaque bars indicate uncorrected significance (p < 0.05), with asterisks denoting effects surviving FDR correction (p < 0.05). For EEG, white markers indicate significant effects (p < 0.05, FDR-corrected across a predefined electrode set; see Methods for details). For the fMRI analyses in A and B, only regions showing significant effects in the preceding ANOVA and slope analyses were tested (Fig. 2); for C, only regions showing a significant within-contraction effect in the Maintain 2 > Maintain 1 contrast were tested (Fig. 4A).

In the EEG, only the low-beta activity at the CP2 electrode was positively correlated with neuromuscular fatigue during late maintenance (r = 0.65, p = 0.001, FDR-corrected), such that greater reductions in MVF were associated with larger decreases in beta power over the right centroparietal cortex (Fig. 5A).

In addition, we tested whether within-contraction neural changes were associated with individual differences in fatigue. Specifically, we correlated the late-to-early maintenance difference in activation (Maintain 2–Maintain 1, pooled across all contractions) (Fig. 4A) with pre-to-post reductions in MVF and with the rate of increase in perceived effort (RPE slope) (one-tailed Pearson, FDR-corrected).

Regarding the fMRI recordings, a left-lateralized corticostriatal circuit showed significant negative correlations with MVF reduction, including left dorsolateral premotor cortex (A6dl: r = −0.56, p = 0.031, FDR corrected), left SMA (A6m: r = −0.49), left dorsolateral and ventromedial putamen, and left globus pallidus (all p < .05, FDR corrected) (Fig. 5C). This reveals that participants showing greater within-contraction increases in activation in these regions also exhibited greater neuromuscular fatigue at the end of the task.

In the EEG, C1 showed a significant positive correlation between the late vs early difference in high-beta power and MVF reduction (r = 0.54, p = 0.029, FDR corrected) (Fig. 5C), indicating that greater neuromuscular fatigue was associated with larger within-contraction high-beta decreases over the left sensorimotor cortex. Together, these results show that the within-contraction neural changes – in terms of both hemodynamic recruitment and beta desynchronization – are associated with the individual magnitude of neuromuscular fatigue accumulated over the task.

### Relationship between neural activity and perceived effort

We then determined whether fatigue-related neural changes tracked the subjective perception of effort, as measured by the RPE every 10 contractions. We computed within-subject Pearson correlations between neural activation and RPE across bins, and tested whether the mean correlation coefficient differed significantly from zero across participants (two-tailed t-test, FDR-corrected).

During initiation, significant negative correlations were observed across bilateral premotor cortex and SMA, bilateral anterior insula, left posterior MCC, and right posterior parietal thalamus (all p < 0.005, FDR-corrected) (Fig. 5B), indicating that bins with higher perceived effort corresponded to reduced activation in these regions. During maintenance phases, no regions survived FDR correction.

In the EEG, we did not observe any significant FDR-corrected correlation between low- or high-beta-band power and RPE in any electrode in the initiation or early maintenance phase. During the late maintenance, a significant bilateral centroparietal cluster emerged in low-beta (CP1, CPz, C1, CP3, CP2; all p < 0.033, FDR corrected), and in high-beta power (CP1, p = 0.012, FDR corrected) (Fig. 5B), revealing that participants reporting higher perceived effort showed larger beta decreases over the sensorimotor cortex across contractions. In the release phase, C3 high-beta power showed a positive relationship with RPE (p = 0.040, FDR corrected). Lastly, we tested whether within-contraction neural changes were associated with individual differences in perceived effort. To this end, we correlated the late-to-early maintenance difference in activation (Fig. 4A) with the rate of increase in perceived effort (RPE slope) (one-tailed Pearson, FDR-corrected). We found no significant correlations in either fMRI or EEG.

## Discussion

The present study provides convergent fMRI and EEG evidence of increased sensorimotor recruitment during motor fatigue, helping reconcile previously divergent findings across these two modalities. In two independent fMRI and EEG samples performing the same prolonged submaximal motor task, sensorimotor activity was more strongly associated with changes in force than with force amplitude. Both modalities showed convergent fatigue-related signatures: during the maintenance phase, sensorimotor recruitment increased alongside greater beta desynchronization, both within and across contractions. In contrast, initiation and release showed distinct temporal profiles, with decreasing fMRI activity during initiation and a shift from increasing to decreasing sensorimotor beta power during release. Our results demonstrate that the magnitude of these neural adaptations further tracks individual fatigability, with neuromuscular fatigue and perceived effort showing distinct relationships with hemodynamic and oscillatory responses.

### Force derivative, rather than force amplitude, preferentially engages the sensorimotor system

Across both fMRI and EEG, we observed that neural activity was more closely related to changes in force than to force amplitude (see Supplementary Results S1-S3). Although previous studies show that M1 BOLD scales with force magnitude (Cramer et al., 2002; Dai et al., 2001), as also observed in our results (Supplementary Figure S4), this relationship depends on force level and motor demands (Keisker et al., 2009; Kuhtz-Buschbeck et al., 2001; Spraker et al., 2007; Thickbroom et al., 1999). Consistent with our findings, sustained low-force contractions have been shown to produce stronger BOLD responses during force initiation and termination than during maintenance (Kuhtz-Buschbeck et al., 2001; Peng & Wang, 2024). Our findings demonstrate that this preferential response to force changes also occurs during handgrip contractions performed at 20% MVF, whereas previous studies observed the same dynamics at relatively low force levels (≤10% MVC). However, because our paradigm was optimized to induce fatigue, the relatively short inter-contraction intervals may have limited the hemodynamic contrast between maintenance and rest. Studies incorporating longer recovery periods will be needed to further characterize neural representations of sustained force.

In contrast to the fMRI findings, which revealed no modulation of motor-area activity by force amplitude, our EEG recordings showed a sustained neural response to force. Specifically, we observed sustained beta desynchronization throughout the force-maintenance period. This is consistent with previous reports of continuous beta desynchronization during sustained contractions (Cassim et al., 2000; Morales Fajardo et al., 2024; Xifra-Porxas et al., 2019), although other studies have instead observed sustained beta synchronization (Baker et al., 1997; Conway et al., 1995; Oya et al., 2020), likely reflecting differences in task intensity. Beta oscillations may therefore provide a more sensitive measure of sustained motor engagement under these conditions, complementing the preferential BOLD response to changes in force.

### Fatigue progressively increases the neural demands of sustained force production

Our results revealed a consistent pattern within and across contractions: as fatigue developed, maintaining the same target force was accompanied by increasing recruitment in the bilateral sensorimotor cortex, SMA, and premotor cortex, along with stronger sensorimotor low-beta desynchronization (Matta et al., 2025). These findings are consistent with a compensatory increase in neural drive as declining force capacity makes the same output progressively more demanding (Behrens et al., 2023; Taylor et al., 2016), in line with previous fMRI studies of sustained submaximal fatigue (Benwell et al., 2007a; Liu et al., 2003; van Duinen et al., 2007). However, in the light of this interpretation, our results on beta-band oscillations, contrast with much of the previous fatigue literature, in which sensorimotor beta power has been reported to increase during fatiguing exercise (Bailey et al., 2008; Bedard et al., 2025; Ciria et al., 2018; Enders et al., 2016; Hosang et al., 2022; Kubitz & Mott, 1996; Lin et al., 2021; Suviseshamuthu et al., 2021; Yang et al., 2009). Yet, our findings are consistent with the inverse relationship between motor BOLD activity and beta power (Formaggio et al., 2008; Stevenson et al., 2011; Yuan et al., 2010) and with broader accounts linking beta desynchronization to greater motor cortical engagement (Engel & Fries, 2010; Pfurtscheller et al., 1996). Interestingly, this inverse relationship between sensorimotor beta power and BOLD activity was recently observed during a fatiguing motor task (Bedard et al., 2025). In this study, beta power increased with fatigue, possibly due to the higher contraction intensity. Overall, the discrepancy with previous reports of increasing beta power may reflect the stage of fatigue examined (Matta et al., 2025), as many paradigms extended to exhaustion, whereas ours captured submaximal fatigue before task failure. Accordingly, more advanced stages of fatigue are associated with greater supraspinal limitations and intracortical inhibition (Benwell et al., 2007b; Gruet et al., 2013; Smith et al., 2007; Søgaard et al., 2006; Taylor et al., 2006), to which motor beta oscillations may be sensitive (Premoli et al., 2017). Nevertheless, it remains unclear why the fMRI and EEG motor effects across contractions, although both supporting increased motor cortical engagement, were not significant in the same half of the task.

Beyond the sensorimotor system, a common set of regions was recruited both within and across contractions, including MCC/dACC, anterior insula, and lateral prefrontal cortex. These regions have repeatedly been implicated in physical fatigue and effort (Chong et al., 2017; Croxson et al., 2009; Hilty et al., 2011; Prévost et al., 2010; Schmidt et al., 2012; Skvortsova et al., 2014), and have been proposed to monitor fatigue-related changes in task-performing systems (Müller & Apps, 2019). Beyond these common regions, we observed specific differences across temporal scales. Within contractions, we observed an additional increase in striatal regions, whereas across contractions, a broader cingulate–prefrontal–subcortical network was involved, particularly during the first half of the task. This distinction echoes evidence that different regions track fatigue at different timescales (Müller et al., 2021). Because changes across contractions cannot be fully dissociated from time-on-task effects, these findings should be considered alongside the associations with individual fatigue markers discussed below.

### Fatigue differentially affects the initiation and release phases

In contrast with the increasing neural recruitment observed during force maintenance, our results reveal a BOLD decrease across contractions during the initiation phase in premotor cortex, SMA, anterior insula, and posterior MCC. Although this finding was not anticipated, given the expected increase in neural recruitment with fatigue, a few factors may account for this pattern. On the one hand, this decrease might reflect the reduction in the rate of force development across contractions, which was associated with several areas including premotor, SMA, and anterior insula (Supplementary Figure S4). On the other hand, repeated execution of the same stereotyped action can progressively reduce its neural demands, thus increasing motor efficiency (Reithler et al., 2010; van Mier et al., 2004). In addition, our EEG findings showed no change in beta power during the initiation phase, in contrast to the decreasing power observed during force maintenance, highlighting the importance of considering distinct task phases when characterizing the neural correlates of fatigue. Future studies using experimental designs specifically tailored to isolate and characterize the initiation phase will be needed to further elucidate its temporal and neural dynamics.

Lastly, the release phase followed a distinct temporal profile. While fMRI activity showed non-monotonic changes, sensorimotor beta power increased during the first half of the task, followed by a decrease in low-beta power during the second half. This pattern may reflect fatigue-related adaptations in force termination, an active component of motor control involving cortical inhibitory mechanisms (Kato et al., 2019; Toma et al., 1999; Toxopeus et al., 2007).

This EEG pattern further contrasts with the progressive decrease in beta power observed during maintenance, although its underlying mechanisms remain unclear. The fMRI findings should be interpreted with caution, particularly because the release phase was short and not experimentally controlled, thus limiting our ability to resolve its neural dynamics.

### Neural adaptations relate differently to neuromuscular fatigue and perceived effort

Our results reveal a negative correlation between the loss of Maximal Voluntary Force before and after the task, and late-maintenance increases across bins in bilateral M1, S1, and premotor cortex, right cerebellum, and bilateral MCC. This finding extends previous evidence showing that maintaining a fixed submaximal output requires progressively greater central motor recruitment (Benwell et al., 2007a; Liu et al., 2003; van Duinen et al., 2007). Here, we show that participants experiencing greater neuromuscular fatigue, as measured by the MVF, exhibit larger increases in neural recruitment. Interestingly, a similar relationship emerged within contractions: participants exhibiting greater overall MVF loss also showed larger late-to-early increases in premotor cortex, SMA, putamen, and globus pallidus, together with stronger sensorimotor beta desynchronization.

Additionally, greater MVF loss was associated with increased recruitment of the cingulate cortex during late maintenance, specifically A24cd and the more caudal A23c. A24cd lies within the dorsal cingulate territory implicated in previous accounts of physical fatigue and effort (Chong et al., 2017; Croxson et al., 2009; Hogan et al., 2019; Klein-Flügge et al., 2016; Müller & Apps, 2019; Shenhav et al., 2013). Its association with MVF loss, but not with perceived effort (RPE), suggests that dACC may contribute to effort-cost monitoring by tracking changes in the neuromuscular state or the control demands it imposes (Müller & Apps, 2019).

Regarding the perception of physical effort, two main accounts have been proposed in the literature (Pageaux, 2016). The afferent-feedback account proposes that perceived effort reflects afferent signals conveyed from the exercising muscles to the brain (Amann et al., 2010; Noble & Robertson, 1996). In contrast, the corollary discharge account proposes that perceived effort scales with the magnitude of the motor command generated by the brain (de Morree et al., 2012; Marcora, 2009; McCloskey, 1981; Zénon et al., 2015). Consistently with this account, our results reveal a negative association between sensorimotor beta power and RPE, with greater beta desynchronization thought to reflect greater motor command (Dal Maso et al., 2012). Conversely, beta synchronization has been linked to the processing and integration of somatosensory afferent signals (Cardellicchio et al., 2020; Cassim et al., 2001; Chung et al., 2017; Hosang et al., 2022; Vinding et al., 2019), although this relationship during fatiguing exercise remains to be fully established. Under this interpretation, our findings would be inconsistent with the afferent-feedback account, which would predict a positive relationship between beta synchronization and RPE.

Overall, our results suggest that MVF loss and RPE are associated with distinct neural mechanisms, as reflected by their differential relationships with BOLD and beta-oscillatory dynamics. This dissociation supports the complementary nature of neuromuscular fatigue and perceived effort as distinct dimensions of motor fatigue (Behrens et al., 2023; Enoka & Duchateau, 2016; Kluger et al., 2013). Importantly, because these associations rely on individual markers of neuromuscular fatigue and perceived effort, they help distinguish fatigue-related adaptations from general time-on-task effects.

## Conclusion

Together, our study provides convergent fMRI and EEG evidence of fatigue-related changes in sensorimotor activity, helping reconcile the apparently contrasting findings reported across these two modalities. Specifically, both modalities indicate that sustaining a contraction over time increasingly recruits sensorimotor and broader cingulo-insular circuits as fatigue accumulates, whereas the activity related to motor initiation and termination follows distinct trajectories. Importantly, the magnitude of these adaptations relates to individual fatigability, with neuromuscular fatigue and perceived effort showing distinct neural correlates. By resolving fatigue-related activity across motor phases, temporal scales, and imaging modalities, our findings provide an integrated account of how the brain adapts motor commands to maintain motor performance over time.

## Methods

### Participants

Twenty-six participants took part in the fMRI study (13 women, age: 24 ± 2 years, mean ± SD). Thirty-two participants took part in the EEG study (18 women, age: 24 ± 4 years). The two groups of participants did not overlap. All participants had no known history of neurological diseases or physical injuries and practiced physical activity once to several times a week. Both studies were approved by the French Ethical ‘Comité de Protection des Personnes’ (number: 2023-A02325-40 and number: 2023-A00412-43). All individuals provided their informed consent.

### Data Acquisition

#### fMRI experiment

Participants were lying in the MRI scanner, holding in their right hand a force dynamometer, continuously recording their force level, and in their left hand a response box, to assess their rating of perceived exertion (RPE). Functional MRI data were acquired using a 3T Philips Achieva dStream scanner (Inserm/Université de Toulouse, UMR1214 ToNIC Technical Platform, Toulouse, France) equipped with a 32-channel head coil. Functional images were acquired using a gradient-echo echo-planar imaging (EPI) sequence with the following parameters: repetition time (TR) = 2000 ms, echo time (TE) = 30 ms, 45 interleaved slices, multiband acceleration factor = 3, SENSE acceleration factor = 1.2, slice thickness = 3 mm, interslice gap = 0 mm, and in-plane resolution = 3 × 3 mm². High-resolution T1-weighted anatomical images were acquired for each participant using a turbo field echo inversion recovery (TFE-IR) sequence with the following parameters: TR = 8.1 ms, TE = 3.7 ms, 170 sagittal slices, and isotropic voxel resolution = 1 × 1 × 1 mm³. Torque was recorded at 1000 Hz using a Biopac MP160 system and AcqKnowledge software.

#### EEG experiment

Participants were seated on a chair, with a force dynamometer in their right hand, and a keyboard in front of them to assess their RPE with their left hand. EEG was recorded using a 64 electrodes Biosemi Active 2 system with 64 Ag-AgCl sintered active electrodes at 2048 Hz. The EEG electrode locations followed the 10–20 international system. The offset was kept below 20 mV using an active gel. Torque was recorded at 2000 Hz using a Biopac MP160 system and AcqKnowledge software. All acquisitions were performed with the light off.

For both experiments, the main task was programmed in Python and displayed through a Windows computer (Resolution: 1920 × 1200; Refresh rate: 60 Hz), using a NiDAQ acquisition card (NI USB-6218, Sample rate: 2000 Hz) to read the torque data (low-pass filtered at 10 Hz) in real-time.

### Experimental Protocol

All participants came to the lab to perform two experimental sessions. In addition, before these sessions, each participant completed a familiarization session during which the experimental task was explained and practiced. This session also allowed us to verify that participants were able to perform the task; those who could not (1 individual on the fMRI experiment, 3 individuals on the EEG experiment) were not included in the study.

In the current paper, we focus only on one of the two experimental sessions and do not mention the other one further, which is part of a larger protocol. The experimental session consisted of 100 contractions performed at a fixed individualized intensity, defined as 20% of participants’ maximal force, or 100 N.m if their maximal force was larger than 400 N (EEG experiment) or 500 N (fMRI experiment). Each contraction lasted 16 s and was separated by 8 s, except the 50^th^ and 51^st^ contractions in the fMRI experiment, which were separated by 2 min due to scanner time acquisition constraints. Contractions were signalled on the screen by a digital clock, running from 0 to 16 s to inform participants of the time of their contraction.

For the fMRI experiment, the clock was displayed on a color changing rectangle, to inform them on their actual force relative to the targeted one. The rectangle’s color was updated online according to the ongoing force produced by the participants: red indicated that participants were below the targeted force, blue above, and green in the aimed range. The green range spanned from -5% to +5% around the targeted force. Each contraction was preceded by a screen displaying a ‘Ready’ signal for 1 s, as well as the number of contractions already performed. Each contraction ended with the contraction time (16 s) that remained on the screen for 1 s, before turning black for 6 s. The same procedure was applied for the EEG experiment, but the color changing rectangle was replaced by a white uniform symbol surrounding the clock that was changing orientation to indicate that force was below (<), above (>) or at (^) the targeted force.

For both experiments, participants warmed-up (15–20 contractions with increasing intensity, approximately from 20–80% of their estimated maximal force). Maximal Voluntary Contractions (MVC) were performed before (2) and after (1, 10 s after the 100^th^ contraction) the main task to assess neuromuscular fatigue. An additional MVC was performed in the middle (1, 10 s after the 50^th^ contraction) of the fMRI experiment. RPE was recorded during the main task each 10^th^ contraction, on a scale ranging from 1 (no effort) to 10 (maximal effort).

### Force analysis

#### Preprocessing

Force was low-passed filtered at 10 Hz.

#### Task analysis

For each contraction, four phases were identified based on each participant’s actual force profile: Initiation, Maintain 1, Maintain 2, and Release. The onset of the Start phase was detected within a window spanning 0.5 s before to 1.5 s after each trigger, defined as the earliest time point at which either the force exceeded a threshold set at the maximum of 5% of pre-task MVC and three times the pre-contraction baseline standard deviation, or the smoothed force derivative exceeded 20% of its local maximum. The end of the Start phase corresponded to the first time point at which the smoothed force derivative remained below 5% of its local maximum over a 200 ms sliding window. The onset of the Release phase was detected around the expected contraction end (16 s after trigger, ±1–2 s), defined as the first time point at which the force derivative fell below 50% of the peak rate of force development observed during Start. Its end was defined as the first point at which the force derivative remained below 10% of its peak descending value over 200 ms, or at which force returned to within 10% of the pre-contraction baseline. The Maintain phase spanned the interval between the end of Start and the onset of Release, and was divided into two equal halves: Maintain 1 and Maintain 2.

#### Pre-Post analysis

The highest force from the two MVCs performed before the task was used to determine the pre-test Maximal Voluntary Force (MVF). The post-test measurement was taken as the highest force recorded during the post-task MVC. The variation rate was calculated as (post – pre)/pre ×100.

### fMRI analysis

#### Preprocessing

fMRI data were preprocessed and analyzed using SPM12. The first three volumes of each run were discarded to allow for signal stabilization. Functional images were then corrected for slice timing and realigned to the first volume to account for head motion. The anatomical T1-weighted image was coregistered to the mean functional image and segmented. Functional images were normalized to the MNI152 standard space using the deformation fields obtained from the segmentation step. Finally, spatial smoothing was applied using an 8-mm full-width at half maximum (FWHM) Gaussian kernel.

#### ROI Definition

Regions of interest (ROIs) were defined based on the neurocognitive framework of motivational fatigue proposed by Müller & Apps (2019), encompassing sensorimotor, interoceptive, and cognitive systems implicated in physical effort and fatigue. ROIs were derived from the Brainnetome atlas and included bilateral primary motor cortex (A4ul), primary somatosensory cortex (A1_2_3ulhf, A1_2_3tru), caudal and ventral premotor cortices (A6cdl, A6cvl), dorsolateral premotor cortex (A6dl), supplementary motor area (A6m), posterior and anterior insula (dId, dIg, dIa), mid-cingulate and anterior cingulate cortices (A24cd, A23c, A24rv, A32p), dorsolateral prefrontal cortex (A46, A9l, A9m), putamen (vmPu, dlPu), globus pallidus (GP), nucleus accumbens (NAC), and sensorimotor thalamus (Stha, mPMtha, PPtha). Cerebellar lobules IV-V, VI, and VIII were drawn from the AAL atlas. All ROIs were combined into a single binary mask used for first- and second-level analyses. For visualization purposes, ROIs were grouped into five categories: Motor (A4ul, A1_2_3ulhf, A1_2_3tru, A6m, A6cdl, A6cvl, A6dl), Cerebellum, Subcortical (dId, dIg, dIa, Stha, mPMtha, PPtha, vmPu, dlPu, GP, NAC), Cingulate (A24cd, A23c, A24rv, A32p), and Frontal (A46, A9l, A9m). This grouping was used only for visualization and not for statistical inference.

#### Motor characterization

We first performed two separate first-level GLMs, using force and the absolute force derivative, respectively, as regressors. Each regressor was z-scored and convolved with the canonical hemodynamic response function (HRF). A third first-level GLM was then computed in which each contraction was divided into four phases: initiation, maintain 1, maintain 2, and release. These phases were defined according to each participant’s actual force profile for each contraction. All phases were contrasted with their respective rest periods. Second-level analyses were then performed on these contrasts.

#### Fatigue within contractions

Using the third first-level GLM, we contrasted the maintain 2 versus maintain 1 phases to assess fatigue occurring within a single contraction, considering the 100 contractions together. Significant voxels in the resulting T-map were intersected with the a priori ROI mask. Within each ROI, contiguous clusters of significant voxels were identified using 26-connectivity, and clusters containing fewer than 10 voxels were excluded. For each ROI, up to two sub-clusters were retained, selected by decreasing peak F-value, provided the distance between their respective peak voxels exceeded 50% of the ROI diameter. *Fatigue across the task.* To assess fatigue-related activation changes across contractions, we estimated a first-level GLM in which the fatigue effect was modeled by binning contractions into groups of 10, yielding 10 fatigue stages (Bins 1–10). This effect was modeled separately for the four contraction phases (Initiation, Maintain 1, Maintain 2, Release), each contrasted against the rest periods from the same bin. Second-level analyses were then performed using a one-way ANOVA with Bin as a fixed factor (p < 0.05, corrected). Activation changes across bins were characterized by applying the same ROI extraction procedure as described above.

For all GLMs, head motion parameters were included as regressors of no interest. For all GLMs - except the first two, rest periods occurring after every tenth contraction were modeled in a separate regressor, as these periods corresponded to the moments when participants rated their perceived effort.

### EEG analysis

#### Preprocessing

EEG data were downsampled offline at 250 Hz. A notch filter, from 47 to 53 Hz, and a high-pass filter, at a cut-off frequency of 1 Hz, were applied. Channels with excessive noise were automatically rejected using the CleanRawData plugin set up with a 5 s “flat line criterion”, a 0.6 “minimum channel correlation”, and a kurtosis superior to five times the mean. On average, 61.7 ± 2.3 (mean ± SD) channels were kept for the analysis. Then, electrodes were re-referenced following a common average reference. An Independent Component Analysis was performed using the Infomax algorithm. The resulting components were labeled using the ICLabel plugin. An automated rejection of all components labeled as muscle, eye, heart, line noise, channel noise, or other, with a probability above 80%, was applied. On average, 13.8 ± 4.7 components were rejected. The previously removed channels were then spherically interpolated. The EEG data were segmented in epochs of 26 s, each starting 5 seconds before the onset of the contraction (as determined by its trigger) and ending 21 s after it.

#### Spectral power

Spectral power was obtained by applying a continuous wavelet transform on the pre-processed epoched EEG data for the frequency range from 2 to 100 Hz. The length of the wavelets was linearly increased from two cycles at 2 Hz to fourty cycles at 40 Hz to optimize the tradeoff between temporal and frequency resolution on the whole frequency range. Spectral power of Theta (4-8 Hz), Low-Beta (Lβ, 13–21 Hz) and High-Beta (Hβ, 21–31 Hz) bands was extracted. Power from the lateral-frontal (F7,F8) and mid-frontal (F3,F4) electrodes were averaged to constitute a “Frontal” cluster. Power from the centro-motor (C3,CP3,C1,CP1) electrodes were averaged to constitute a “Sensorimotor” cluster.

#### Motor characterization

To examine the temporal coupling between beta power and force production, single-trial dot-product correlations were computed between EEG time-frequency data and both the force signal and its absolute temporal derivative (dF/dt), separately for low-beta (13–21 Hz) and high-beta (21–31 Hz) bands. For each subject, trial, and electrode, the EEG and force signals were first z-scored across time, then their point-wise product was averaged across time points to yield a single correlation value per trial.

To quantify the spatial specificity of each signal to motor cortex, a focus ratio was computed as the mean absolute correlation over motor electrodes (C3, C1, CP1, CP3) divided by that over all remaining electrodes, where values above 1 indicate preferential motor coupling. Spatial specificity was further assessed by normalizing each subject’s absolute correlation map by its mean across electrodes – removing amplitude differences while preserving topographic structure.

#### Fatigue within contractions

For each trial, beta power was normalized by the mean pre-contraction baseline ([-3000, -1000] ms). The difference Maintain 2 − Maintain 1 was then computed at sensorimotor (C3, C1, CP1, CP3) and frontal (F3, F4, F7, F8) electrodes and tested against zero using one-sample t-tests, FDR-corrected across frequency bands.

#### Fatigue across the task

To assess fatigue-related changes in beta power across the task, the 100 contractions were divided into 10 successive bins of 10 contractions each. For each bin, phase-specific beta power was averaged across trials within the bin, separately for sensorimotor (C3, C1, CP1, CP3) and frontal (F3, F4, F7, F8) electrode clusters. Power was normalized by the mean of contractions 2–5, used as a reference baseline reflecting the early stable period of the task. Linear slopes were then estimated over the first five bins (early) and the last five bins (late) separately.

#### Correlation analyses

For electrode-wise correlation analyses with neuromuscular fatigue and perceived effort, the electrode set was extended beyond the sensorimotor and frontal clusters used in the main analyses to provide broader sensorimotor coverage. Analyses included 14 electrodes (C3, C1, CP1, CP3, Cz, CPz, C2, C4, CP2, CP4, F3, F4, F7, F8).

### Statistical analyses

Behavioral data were analyzed using paired-samples t-tests to assess pre-to-post differences in maximal voluntary force (MVF) and one-sample t-tests to assess the significance of RPE slopes across bins. In the fMRI experiment, changes in MVF across pre-, mid-, and post-task measurements were additionally assessed using a repeated-measures ANOVA, followed by Bonferroni-corrected paired-samples t-tests. Between-experiment differences in pre-to-post MVF reduction and RPE slopes were assessed using independent-samples t-tests, complemented by Bayes Factors to quantify evidence for the null hypothesis. For fMRI, second-level analyses used FWE-corrected thresholds (p < 0.05) unless otherwise stated. Correlations between neural activation slopes and behavioral measures were assessed using Pearson correlations, FDR-corrected across ROIs. For EEG, one-sample t-tests against zero were used for group-level inference on single-trial force-power correlations, within-contraction fatigue (Maintain 2 − Maintain 1), and fatigue slopes across the task, with Benjamini-Hochberg FDR correction applied across electrodes, frequency bands, or phases as appropriate. For electrode-wise correlations with neuromuscular fatigue and perceived effort, p-values were FDR-corrected across the predefined 14-electrode set, separately for each frequency band and contraction phase. All statistical analyses were performed in MATLAB.

## Acknowledgements

We are grateful to the MRI technical platform Inserm/Université de Toulouse UMR1214 ToNIC, especially to Frédéric Brouillet and Sandrine Feldtrauer for their assistance and time dedicated to fMRI data acquisition. We thank Jade Silvert, Marina Mandoli, Evan Cerqueira, Flavien Duluc and Anatole Pineau, for their help with the EEG data acquisition. We also thank Laurence Dricot and Mathias Pessiglione for their time and advice with fMRI data processing during the early stages of the analysis. Finally, we would like to thank Nathalie Vayssière for her help in obtaining the ethical approvals, and Hélène Gros for her support in scheduling MRI sessions.

## References

1. Alegre, M., Labarga, A., Gurtubay, I. G., Iriarte, J., Malanda, A., & Artieda, J. (2003). Movement-related changes in cortical oscillatory activity in ballistic, sustained and negative movements. Experimental Brain Research, 148(1), 17-25. 10.1007/s00221-002-1255-x

2. Amann, M., Blain, G. M., Proctor, L. T., Sebranek, J. J., Pegelow, D. F., & Dempsey, J. A. (2010). Group III and IV muscle afferents contribute to ventilatory and cardiovascular response to rhythmic exercise in humans. Journal of applied physiology, 109(4), 966-976.

3. Bailey, S. P., Hall, E. E., Folger, S. E., & Miller, P. C. (2008). Changes in EEG during graded exercise on a recumbent cycle ergometer. Journal of Sports Science & Medicine, 7(4), 505-511.

4. Baker, S. N., Olivier, E., & Lemon, R. N. (1997). Coherent oscillations in monkey motor cortex and hand muscle EMG show task-dependent modulation. The Journal of Physiology, 501 *( Pt 1)*(Pt 1), 225-241. 10.1111/j.1469-7793.1997.225bo.x

5. Barone, J., & Rossiter, H. E. (2021). Understanding the Role of Sensorimotor Beta Oscillations. Frontiers in Systems Neuroscience, 15, 655886. 10.3389/fnsys.2021.655886

6. Bedard, P., Knutson, K. M., McGurrin, P. M., Vial, F., Popa, T., Horovitz, S. G., Hallett, M., Nath, A., & Walitt, B. (2025). Multimodal neuroimaging of fatigability development. Imaging Neuroscience, 3, IMAG.a.132. 10.1162/IMAG.a.132

7. Behrens, M., Gube, M., Chaabene, H., Prieske, O., Zenon, A., Broscheid, K.-C., Schega, L., Husmann, F., & Weippert, M. (2023). Fatigue and Human Performance : An Updated Framework. *Sports Medicine (Auckland*, N.Z.), 53(1), 7-31. 10.1007/s40279-022-01748-2

8. Benwell, N. M., Mastaglia, F. L., & Thickbroom, G. W. (2007a). Changes in the functional MR signal in motor and non-motor areas during intermittent fatiguing hand exercise. Experimental Brain Research, 182(1), 93-97. 10.1007/s00221-007-0973-5

9. Benwell, N. M., Mastaglia, F. L., & Thickbroom, G. W. (2007b). Differential changes in long-interval intracortical inhibition and silent period duration during fatiguing hand exercise. Experimental brain research, 179(2), 255-262.

10. Berchicci, M., Menotti, F., Macaluso, A., & Di Russo, F. (2013). The neurophysiology of central and peripheral fatigue during sub-maximal lower limb isometric contractions. Frontiers in Human Neuroscience, 7, 135. 10.3389/fnhum.2013.00135

11. Cadoret, G., & Smith, A. M. (1997). Comparison of the neuronal activity in the SMA and the ventral cingulate cortex during prehension in the monkey. Journal of Neurophysiology, 77(1), 153-166. 10.1152/jn.1997.77.1.153

12. Cardellicchio, P., Hilt, P. M., Dolfini, E., Fadiga, L., & D’Ausilio, A. (2020). Beta rebound as an index of temporal integration of somatosensory and motor signals. Frontiers in systems neuroscience, 14, 63.

13. Cassim, F., Monaca, C., Szurhaj, W., Bourriez, J.-L., Defebvre, L., Derambure, P., & Guieu, J.-D. (2001). Does post-movement beta synchronization reflect an idling motor cortex? Neuroreport, 12(17), 3859-3863.

14. Cassim, F., Szurhaj, W., Sediri, H., Devos, D., Bourriez, J., Poirot, I., Derambure, P., Defebvre, L., & Guieu, J. (2000). Brief and sustained movements : Differences in event-related (de)synchronization (ERD/ERS) patterns. Clinical Neurophysiology: Official Journal of the International Federation of Clinical Neurophysiology, 111(11), 2032-2039. 10.1016/s1388-2457(00)00455-7

15. Chong, T. T.-J., Apps, M., Giehl, K., Sillence, A., Grima, L. L., & Husain, M. (2017). Neurocomputational mechanisms underlying subjective valuation of effort costs. PLoS biology, 15(2), e1002598.

16. Chung, J. W., Ofori, E., Misra, G., Hess, C. W., & Vaillancourt, D. E. (2017). Beta-band activity and connectivity in sensorimotor and parietal cortex are important for accurate motor performance. Neuroimage, 144, 164-173.

17. Ciria, L. F., Perakakis, P., Luque-Casado, A., & Sanabria, D. (2018). Physical exercise increases overall brain oscillatory activity but does not influence inhibitory control in young adults. NeuroImage, 181, 203-210. 10.1016/j.neuroimage.2018.07.009

18. Conway, B. A., Halliday, D. M., Farmer, S. F., Shahani, U., Maas, P., Weir, A. I., & Rosenberg, J. R. (1995). Synchronization between motor cortex and spinal motoneuronal pool during the performance of a maintained motor task in man. The Journal of Physiology, 489 ( Pt 3)(Pt 3), 917-924. 10.1113/jphysiol.1995.sp021104

19. Cramer, S. C., Weisskoff, R. M., Schaechter, J. D., Nelles, G., Foley, M., Finklestein, S. P., & Rosen, B. R. (2002). Motor cortex activation is related to force of squeezing. Human Brain Mapping, 16(4), 197-205. 10.1002/hbm.10040

20. Croxson, P. L., Walton, M. E., O’Reilly, J. X., Behrens, T. E. J., & Rushworth, M. F. S. (2009). Effort-based cost-benefit valuation and the human brain. The Journal of Neuroscience: The Official Journal of the Society for Neuroscience, 29(14), 4531-4541. 10.1523/JNEUROSCI.4515-08.2009

21. Dai, T. H., Liu, J. Z., Sahgal, V., Brown, R. W., & Yue, G. H. (2001). Relationship between muscle output and functional MRI-measured brain activation. Experimental Brain Research, 140(3), 290-300. 10.1007/s002210100815

22. Dal Maso, F., Longcamp, M., & Amarantini, D. (2012). Training-related decrease in antagonist muscles activation is associated with increased motor cortex activation : Evidence of central mechanisms for control of antagonist muscles. Experimental Brain Research, *220*(3-4), 287-295. 10.1007/s00221-012-3137-1

23. de Morree, H. M., Klein, C., & Marcora, S. M. (2012). Perception of effort reflects central motor command during movement execution. Psychophysiology, 49(9), 1242-1253. 10.1111/j.1469-8986.2012.01399.x

24. Enders, H., Cortese, F., Maurer, C., Baltich, J., Protzner, A. B., & Nigg, B. M. (2016). Changes in cortical activity measured with EEG during a high-intensity cycling exercise. Journal of Neurophysiology, 115(1), 379-388. 10.1152/jn.00497.2015

25. Engel, A. K., & Fries, P. (2010). Beta-band oscillations—Signalling the status quo? Current Opinion in Neurobiology, 20(2), 156-165. 10.1016/j.conb.2010.02.015

26. Enoka, R. M., & Duchateau, J. (2008). Muscle fatigue : What, why and how it influences muscle function. The Journal of Physiology, 586(1), 11-23. 10.1113/jphysiol.2007.139477

27. Enoka, R. M., & Duchateau, J. (2016). Translating Fatigue to Human Performance. Medicine and Science in Sports and Exercise, 48(11), 2228-2238. 10.1249/MSS.0000000000000929

28. Formaggio, E., Storti, S. F., Avesani, M., Cerini, R., Milanese, F., Gasparini, A., Acler, M., Pozzi Mucelli, R., Fiaschi, A., & Manganotti, P. (2008). EEG and FMRI coregistration to investigate the cortical oscillatory activities during finger movement. Brain Topography, 21(2), 100-111. 10.1007/s10548-008-0058-1

29. Gandevia, S. C. (2001). Spinal and supraspinal factors in human muscle fatigue. Physiological Reviews, 81(4), 1725-1789. 10.1152/physrev.2001.81.4.1725

30. Gruet, M., Temesi, J., Rupp, T., Levy, P., Millet, G., & Verges, S. (2013). Stimulation of the motor cortex and corticospinal tract to assess human muscle fatigue. Neuroscience, 231, 384-399.

31. Hilty, L., Jäncke, L., Luechinger, R., Boutellier, U., & Lutz, K. (2011). Limitation of physical performance in a muscle fatiguing handgrip exercise is mediated by thalamo-insular activity. Human Brain Mapping, 32(12), 2151-2160. 10.1002/hbm.21177

32. Hogan, P. S., Galaro, J. K., & Chib, V. S. (2019). Roles of Ventromedial Prefrontal Cortex and Anterior Cingulate in Subjective Valuation of Prospective Effort. Cerebral Cortex, 29(10), 4277-4290. 10.1093/cercor/bhy310

33. Hosang, L., Mouchlianitis, E., Guérin, S., & Karageorghis, C. (2022). Effects of exercise on electroencephalography-recorded neural oscillations : A systematic review. International Review of Sport and Exercise Psychology, 1-54. 10.1080/1750984X.2022.2103841

34. Kato, K., Vogt, T., & Kanosue, K. (2019). Brain activity underlying muscle relaxation. Frontiers in physiology, 10, 1457.

35. Keisker, B., Hepp-Reymond, M., Blickenstorfer, A., Meyer, M., & Kollias, S. S. (2009). Differential force scaling of fine-graded power grip force in the sensorimotor network. Human brain mapping, 30(8), 2453-2465.

36. Kilavik, B. E., Zaepffel, M., Brovelli, A., MacKay, W. A., & Riehle, A. (2013). The ups and downs of β oscillations in sensorimotor cortex. Experimental Neurology, 245, 15-26. 10.1016/j.expneurol.2012.09.014

37. Klein-Flügge, M. C., Kennerley, S. W., Friston, K., & Bestmann, S. (2016). Neural signatures of value comparison in human cingulate cortex during decisions requiring an effort-reward trade-off. Journal of Neuroscience, 36(39), 10002-10015.

38. Kluger, B. M., Krupp, L. B., & Enoka, R. M. (2013). Fatigue and fatigability in neurologic illnesses : Proposal for a unified taxonomy. Neurology, 80(4), 409-416. 10.1212/WNL.0b013e31827f07be

39. Kubitz, K. A., & Mott, A. A. (1996). EEG power spectral densities during and after cycle ergometer exercise. Research Quarterly for Exercise and Sport, 67(1), 91-96. 10.1080/02701367.1996.10607929

40. Kuhtz-Buschbeck, J. P., Ehrsson, H. H., & Forssberg, H. (2001). Human brain activity in the control of fine static precision grip forces : An fMRI study. The European Journal of Neuroscience, 14(2), 382-390. 10.1046/j.0953-816x.2001.01639.x

41. Lin, M.-A., Meng, L.-F., Ouyang, Y., Chan, H.-L., Chang, Y.-J., Chen, S.-W., & Liaw, J.-W. (2021). Resistance-induced brain activity changes during cycle ergometer exercises. *BMC Sports Science*, Medicine & Rehabilitation, 13(1), 27. 10.1186/s13102-021-00252-w

42. Liu, J. Z., Shan, Z. Y., Zhang, L. D., Sahgal, V., Brown, R. W., & Yue, G. H. (2003). Human brain activation during sustained and intermittent submaximal fatigue muscle contractions : An FMRI study. Journal of Neurophysiology, 90(1), 300-312. 10.1152/jn.00821.2002

43. Marcora, S. (2009). Perception of effort during exercise is independent of afferent feedback from skeletal muscles, heart, and lungs. *Journal of Applied Physiology (Bethesda*, Md.: 1985), *106*(6), 2060-2062. 10.1152/japplphysiol.90378.2008

44. Matta, P.-M., Baurès, R., Duclay, J., & Alamia, A. (2025). Modulation of beta oscillatory dynamics in motor and frontal areas during physical fatigue. Communications Biology, 8(1), 687. 10.1038/s42003-025-08122-8

45. McCloskey, D. (1981). Corollary discharges : Motor commands and perception. Handbook of physiology, 2, 1415-1447.

46. Morales Fajardo, K., Yan, X., Lungoci, G., Casado Sánchez, M., Mitsis, G. D., & Boudrias, M.-H. (2024). The Modulatory Effects of Transcranial Alternating Current Stimulation on Brain Oscillatory Patterns in the Beta Band in Healthy Older Adults. Brain Sciences, 14(12), 1284. 10.3390/brainsci14121284

47. Müller, T., & Apps, M. A. J. (2019). Motivational fatigue : A neurocognitive framework for the impact of effortful exertion on subsequent motivation. Neuropsychologia, 123, 141-151. 10.1016/j.neuropsychologia.2018.04.030

48. Müller, T., Klein-Flügge, M. C., Manohar, S. G., Husain, M., & Apps, M. A. J. (2021). Neural and computational mechanisms of momentary fatigue and persistence in effort-based choice. Nature Communications, 12(1), 4593. 10.1038/s41467-021-24927-7

49. Noble, B., & Robertson, R. (1996). Perceived Exertion. Champaign, IL: Human Kinet*-*21. ics Books.

50. Oya, T., Takei, T., & Seki, K. (2020). Distinct sensorimotor feedback loops for dynamic and static control of primate precision grip. Communications Biology, 3(1), 156. 10.1038/s42003-020-0861-0

51. Pageaux, B. (2016). Perception of effort in Exercise Science : Definition, measurement and perspectives. European Journal of Sport Science, 16(8), 885-894. 10.1080/17461391.2016.1188992

52. Peng, Y., & Wang, Z. (2024). Differential Cortical and Subcortical Activations during Different Stages of Muscle Control : A Functional Magnetic Resonance Imaging Study. Brain Sciences, 14(4), 404. 10.3390/brainsci14040404

53. Pfurtscheller, G., Stancák, A., & Neuper, C. (1996). Post-movement beta synchronization. A correlate of an idling motor area? Electroencephalography and Clinical Neurophysiology, 98(4), 281-293. 10.1016/0013-4694(95)00258-8

54. Post, M., Steens, A., Renken, R., Maurits, N. M., & Zijdewind, I. (2009). Voluntary activation and cortical activity during a sustained maximal contraction : An fMRI study. Human Brain Mapping, 30(3), 1014-1027. 10.1002/hbm.20562

55. Premoli, I., Bergmann, T. O., Fecchio, M., Rosanova, M., Biondi, A., Belardinelli, P., & Ziemann, U. (2017). The impact of GABAergic drugs on TMS-induced brain oscillations in human motor cortex. Neuroimage, 163, 1-12.

56. Prévost, C., Pessiglione, M., Météreau, E., Cléry-Melin, M.-L., & Dreher, J.-C. (2010). Separate valuation subsystems for delay and effort decision costs. The Journal of Neuroscience: The Official Journal of the Society for Neuroscience, 30(42), 14080-14090. 10.1523/JNEUROSCI.2752-10.2010

57. Reithler, J., van Mier, H. I., & Goebel, R. (2010). Continuous motor sequence learning : Cortical efficiency gains accompanied by striatal functional reorganization. NeuroImage, 52(1), 263-276.

58. Schmidt, L., Lebreton, M., Cléry-Melin, M.-L., Daunizeau, J., & Pessiglione, M. (2012). Neural Mechanisms Underlying Motivation of Mental Versus Physical Effort. PLOS Biology, 10(2), e1001266. 10.1371/journal.pbio.1001266

59. Shenhav, A., Botvinick, M. M., & Cohen, J. D. (2013). The expected value of control : An integrative theory of anterior cingulate cortex function. Neuron, 79(2), 217-240. 10.1016/j.neuron.2013.07.007

60. Skvortsova, V., Palminteri, S., & Pessiglione, M. (2014). Learning to minimize efforts versus maximizing rewards : Computational principles and neural correlates. The Journal of Neuroscience, 34(47), 15621-15630.

61. Slobounov, S., Hallett, M., & Newell, K. M. (2004). Perceived effort in force production as reflected in motor-related cortical potentials. Clinical Neurophysiology: Official Journal of the International Federation of Clinical Neurophysiology, 115(10), 2391-2402. 10.1016/j.clinph.2004.05.021

62. Smith, J. L., Martin, P. G., Gandevia, S. C., & Taylor, J. L. (2007). Sustained contraction at very low forces produces prominent supraspinal fatigue in human elbow flexor muscles. *Journal of Applied Physiology (Bethesda*, Md.: 1985), *103*(2), 560-568. 10.1152/japplphysiol.00220.2007

63. Søgaard, K., Gandevia, S. C., Todd, G., Petersen, N. T., & Taylor, J. L. (2006). The effect of sustained low-intensity contractions on supraspinal fatigue in human elbow flexor muscles. The Journal of Physiology, 573(Pt 2), 511-523. 10.1113/jphysiol.2005.103598

64. Spraker, M. B., Yu, H., Corcos, D. M., & Vaillancourt, D. E. (2007). Role of individual basal ganglia nuclei in force amplitude generation. Journal of Neurophysiology, 98(2), 821-834. 10.1152/jn.00239.2007

65. Stevenson, C. M., Brookes, M. J., & Morris, P. G. (2011). β-Band correlates of the fMRI BOLD response. Human Brain Mapping, 32(2), 182-197. 10.1002/hbm.21016

66. Suviseshamuthu, E., Handiru, V., Allexandre, D., Hoxha, A., Saleh, S., & Yue, G. (2021). EEG-Based Spectral Analysis Showing Brainwave Changes Related to Modulating Progressive Fatigue During a Prolonged Intermittent Motor Task. Frontiers in Human Neuroscience. 10.1101/2021.09.08.458591

67. Taylor, J. L., Amann, M., Duchateau, J., Meeusen, R., & Rice, C. L. (2016). Neural Contributions to Muscle Fatigue : From the Brain to the Muscle and Back Again. Medicine and Science in Sports and Exercise, 48(11), 2294-2306. 10.1249/MSS.0000000000000923

68. Taylor, J. L., Todd, G., & Gandevia, S. C. (2006). Evidence for a supraspinal contribution to human muscle fatigue. Clinical and Experimental Pharmacology & Physiology, 33(4), 400-405. 10.1111/j.1440-1681.2006.04363.x

69. Thickbroom, G., Phillips, B., Morris, I., Byrnes, M., Sacco, P., & Mastaglia, F. (1999). Differences in functional magnetic resonance imaging of sensorimotor cortex during static and dynamic finger flexion. Experimental Brain Research, 126(3), 431-438.

70. Toma, K., Honda, M., Hanakawa, T., Okada, T., Fukuyama, H., Ikeda, A., Nishizawa, S., Konishi, J., & Shibasaki, H. (1999). Activities of the primary and supplementary motor areas increase in preparation and execution of voluntary muscle relaxation : An event-related fMRI study. The Journal of Neuroscience: The Official Journal of the Society for Neuroscience, 19(9), 3527-3534. 10.1523/JNEUROSCI.19-09-03527.1999

71. Toxopeus, C. M., de Vries, P. M., de Jong, B. M., Johnson, K. A., George, M. S., Bohning, D. E., Walker, J., & Leenders, K. L. (2007). Cerebral activation patterns related to initiation and inhibition of hand movement. Neuroreport, 18(15), 1557-1560. 10.1097/WNR.0b013e3282efa0a2

72. van Duinen, H., Renken, R., Maurits, N., & Zijdewind, I. (2007). Effects of motor fatigue on human brain activity, an fMRI study. NeuroImage, 35(4), 1438-1449. 10.1016/j.neuroimage.2007.02.008

73. van Mier, H. I., Perlmutter, J. S., & Petersen, S. E. (2004). Functional changes in brain activity during acquisition and practice of movement sequences. Motor control, 8(4), 500-520.

74. Vinding, M. C., Tsitsi, P., Piitulainen, H., Waldthaler, J., Jousmäki, V., Ingvar, M., Svenningsson, P., & Lundqvist, D. (2019). Attenuated beta rebound to proprioceptive afferent feedback in Parkinson’s disease. Scientific reports, 9(1), 2604.

75. Xifra-Porxas, A., Niso, G., Larivière, S., Kassinopoulos, M., Baillet, S., Mitsis, G. D., & Boudrias, M.-H. (2019). Older adults exhibit a more pronounced modulation of beta oscillations when performing sustained and dynamic handgrips. NeuroImage, 201, 116037. 10.1016/j.neuroimage.2019.116037

76. Yang, Q., Fang, Y., Sun, C.-K., Siemionow, V., Ranganathan, V. K., Khoshknabi, D., Davis, M. P., Walsh, D., Sahgal, V., & Yue, G. H. (2009). Weakening of functional corticomuscular coupling during muscle fatigue. Brain Research, 1250, 101-112. 10.1016/j.brainres.2008.10.074

77. Yang, Q., Wang, X., Fang, Y., Siemionow, V., Yao, W., & Yue, G. H. (2011). Time-dependent cortical activation in voluntary muscle contraction. The Open Neuroimaging Journal, 5, 232-239. 10.2174/1874440001105010232

78. Yuan, H., Liu, T., Szarkowski, R., Rios, C., Ashe, J., & He, B. (2010). Negative covariation between task-related responses in alpha/beta-band activity and BOLD in human sensorimotor cortex : An EEG and fMRI study of motor imagery and movements. NeuroImage, 49(3), 2596-2606. 10.1016/j.neuroimage.2009.10.028

79. Zénon, A., Sidibé, M., & Olivier, E. (2015). Disrupting the supplementary motor area makes physical effort appear less effortful. The Journal of Neuroscience: The Official Journal of the Society for Neuroscience, 35(23), 8737-8744. 10.1523/JNEUROSCI.3789-14.2015

