## Supplementary Information for "EEG and fMRI reveal convergent neural signatures of motor fatigue within and across contractions"


### Supplementary Results

#### Neural correlates of force dynamics

We first examined brain activity using the raw force amplitude signal, convolved with the hemodynamic response function (HRF), as the regressor of interest. We did not detect any significant activation (FWE-corrected, $p < 0.05$) within our ROI mask covering sensorimotor, interoceptive, and cognitive regions involved in fatigue (see Methods for details). To corroborate this lack of activation, we performed an additional whole-brain analysis at a lenient threshold ($p < 0.001$, uncorrected), which revealed activations confined to bilateral occipital and visual motion areas, likely reflecting the processing of visual force feedback, with no significant activation observed in motor regions. However, when using the HRF-convolved absolute force derivative as a regressor – reflecting force changes at contraction onset and offset rather than sustained force level – we found robust activations across a broad sensorimotor and subcortical network (FWE-corrected, $p < 0.05$) (Supplementary Figure S1). Activations encompassed the primary sensorimotor cortex contralateral to the performing hand (M1, S1), bilateral SMA and premotor cortices, bilateral cerebellum, bilateral insula, and a subcortical network including bilateral basal ganglia, thalamus, right MCC, and left subthalamic area (full details in Supplementary Table S1). These results indicate that sustained force production at 20% MVC does not elicit a BOLD response that covaries with instantaneous force amplitude. Although consistent with previous findings from sustained contractions at lower force levels ($\leq$ 10% MVC) (Kuhtz-Buschbeck et al., 2001; Peng & Wang, 2024), this result extends these observations to a higher force level and a handgrip task. In contrast, dynamic modulation of force output robustly engages a broad sensorimotor and subcortical network.

We conducted a similar analysis in the EEG data, examining the relationship between beta power and force production at the single-contraction level using dot-product correlations between beta-power and both the force signal and its absolute temporal derivative (i.e., $|dF/dt|$). Beta power was negatively correlated with force amplitude across all electrodes in both low and high beta (mean $r = -0.10$ and $-0.07$, respectively), with significant correlations at all 64 electrodes in low beta and 60 of 64 electrodes in high beta (FDR-corrected $p < 0.05$; non significant electrodes were AF7, Fpz, Fp2, AF8). Similar but weaker negative correlations were observed with $|dF/dt|$ (low beta: $r = -0.03$; high beta: $r = -0.04$), reaching significance at 64 electrodes in both sub-bands (FDR-corrected $p < 0.05$). Interestingly, dot-product correlations were more negative over sensorimotor electrodes, indicating a spatially specific relationship between beta power and force production (Supplementary Figure S1). Consistently, a normalized electrode-wise comparison between $|dF/dt|$ and force dot-products showed greater relative $|dF/dt|$ over contralateral motor electrodes in low beta, but not in high beta (Supplementary Figure S2). This low beta specificity may reflect its stronger association with upper-limb sensorimotor representations (Neuper & Pfurtscheller, 2001; Pfurtscheller et al., 2000).

Together, these results indicate that beta desynchronization tracks both force amplitude and force changes, with greater motor cortical specificity for the latter in low beta. This parallels the fMRI finding that the force-derivative regressor yielded more specific sensorimotor activations.

### Phase-specific activations

To better characterize the phase-specific profile of motor-related activation, we conducted separate GLM in which each contraction was divided into four phases (initiation, early maintenance, late maintenance, release), individually defined for each participant and contraction based on the actual force profile (Fig. 1; see Methods for details). Each phase was then contrasted against rest (FWE-corrected at $p < 0.05$ for each contrast; Supplementary Tables S2–S3). The initiation phase recruited a broad bilateral and contralateral sensorimotor network encompassing left M1, bilateral premotor cortices, left S1, bilateral cerebellar lobules IV-V, VI and VIII, and bilateral anterior insula. Neither early nor late maintenance phases yielded significant activations, suggesting that once force output is stabilized, neural activity no longer follows the regressors modelling sustained force production. The release phase was characterized by bilateral M1 activation alongside bilateral S1, SMA, and MCC (Supplementary Figure S3).

Similarly, the EEG analysis revealed stronger beta desynchronization during initiation and release relative to maintenance, though desynchronization remained present throughout both maintenance phases. These results suggest a greater sensitivity of beta oscillations to submaximal sustained force compared to the BOLD signal (Supplementary Figure S3).

### Phase-specific relationships between neural activity and force dynamics

Beyond characterizing which regions are engaged by force dynamics, we examined whether the magnitude of neural activation scaled with force output on a bin-by-bin basis. To this end, we correlated bin-averaged force amplitude and peak $|dF/dt|$ with BOLD activation across ROIs for each phase (Pearson, FDR-corrected), using the ROI set identified by the force derivative GLM, as no regions survived the force amplitude GLM even at lenient thresholds.

During contraction initiation, $|dF/dt|$ amplitude showed significant positive correlations across a broad bilateral premotor network including bilateral dorsolateral and ventrolateral premotor cortex (A6cdl, A6cvl), bilateral SMA (A6m), left dorsal premotor cortex (A6dl), bilateral cerebellar lobule VI, and bilateral anterior and posterior insula – indicating that contractions initiated with a higher rate of force development recruited these regions more strongly. Force amplitude showed a more restricted pattern, with only bilateral anterior insula surviving FDR correction. During early maintenance, no correlations survived FDR correction for either variable. During late maintenance (Maintain2), force amplitude showed robust positive correlations across bilateral M1, S1, premotor cortex, and bilateral cerebellum, while $|dF/dt|$ showed no significant correlations – consistent with the minimal force variability during the maintenance plateau. During contraction release, no fMRI correlations survived FDR correction (Supplementary Figure S4).

A complementary EEG analysis correlated trial-averaged force amplitude and $|dF/dt|$ with beta power across electrodes for each phase (Pearson correlations, FDR-corrected across all electrodes). During initiation, no correlations survived FDR correction, although an uncorrected association was observed at CPz in Low Beta for $|dF/dt|$ ($r = -0.046$, uncorrected $p = 0.008$). During early maintenance, no systematic association was observed, although two isolated Low Beta correlations of opposite sign survived FDR correction at F8 and P6. During late maintenance, force amplitude showed significant negative correlations with Low Beta power at the contralateral central electrodes C1 and C3 ($r = -0.067$ and $-0.069$; FDR-corrected $p = 0.047$ and $0.038$, respectively), indicating that trials with higher sustained force were associated with greater beta desynchronization over contralateral sensorimotor cortex – mirroring the fMRI pattern. During contraction release, $|dF/dt|$ showed widespread positive correlations with Low Beta power, while force amplitude showed widespread negative correlations (all FDR-corrected $p < 0.05$). No correlations with High Beta survived FDR correction in any phase (Supplementary Figure S4).

Together, these results reveal a phase-dependent dissociation convergent across fMRI and EEG: premotor and cerebellar regions track the rate of force initiation, while M1, S1, and contralateral sensorimotor Low Beta power track sustained force level during late maintenance. This complements the phase-specific contrast analysis – while the group-level comparison against rest did not reveal significant M1 activation during maintenance, M1 activation nonetheless scales with the level of sustained force across bins and participants. Notably, given that all participants targeted the same relative force level (20% MVC), the force variance across bins is inherently small, making this a particularly sensitive demonstration of M1's ability to track fine-grained differences in sustained force output.

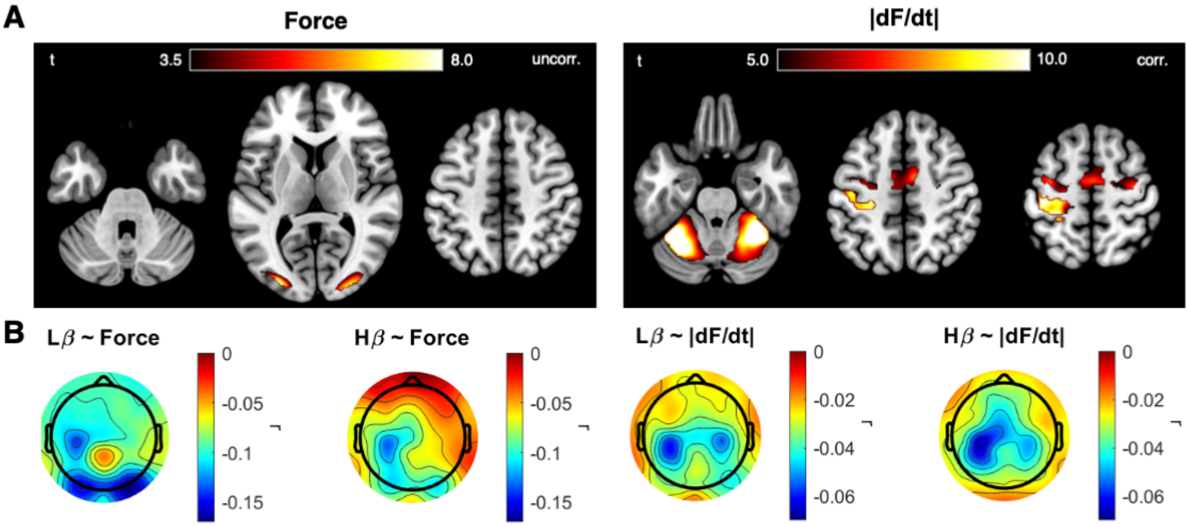


Figure S1: Neural correlates of force production.

A. fMRI activation associated with the force amplitude (Force; left) and the absolute force derivative ($|dF/dt|$; right). Statistical maps are displayed at $p < 0.001$ uncorrected for Force (left) and at $p < 0.05$ FWE-corrected for $|dF/dt|$. B. Scalp distributions of single-trial dot-product correlations between low ($L\beta$) and high beta ($H\beta$) power and force (left) or $|dF/dt|$ (right). Significant negative correlations were observed at nearly all electrodes (see text for details).

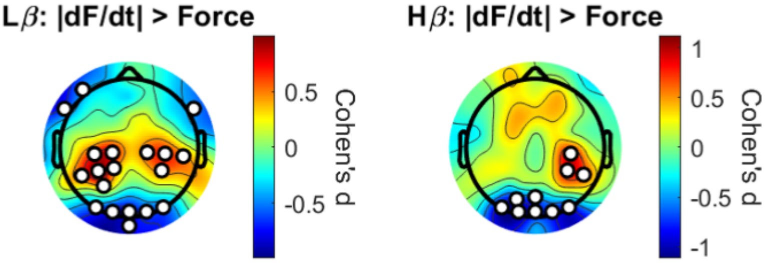


Figure S2: Spatial specificity of beta activity for force derivative and force amplitude

Electrode-wise comparison of the relative spatial specificity of beta dot-product values for $|dF/dt|$ versus Force. Individual EEG dot-product maps were normalized by their mean absolute value across electrodes, separately for each beta band and force regressor, prior to comparison to account for differences in overall dot-product magnitude. Topographies show Cohen's d for the $|dF/dt|$ versus Force comparison; white markers indicate significant differences (FDR-corrected $p < 0.05$).

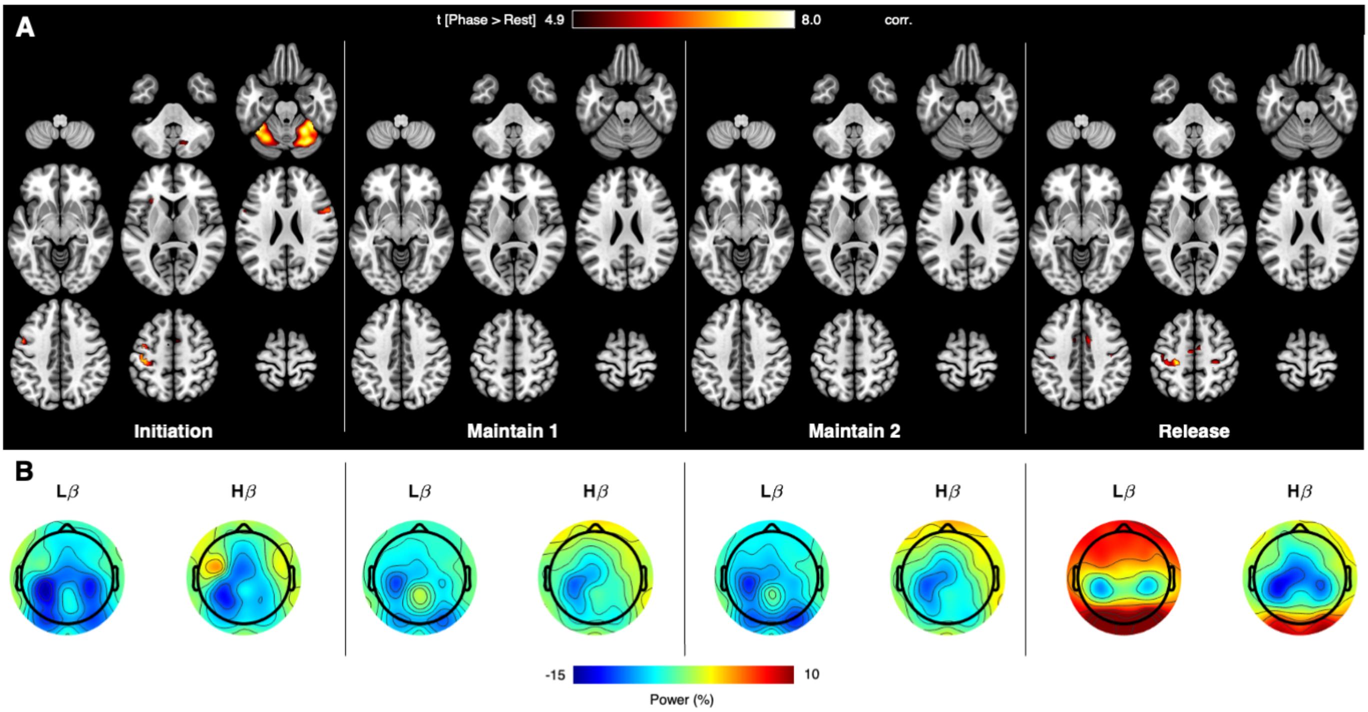


Figure S3: Phase-specific neural activity during force production.

A. fMRI activation during contraction initiation, early maintenance (Maintain 1), late maintenance (Maintain 2), and release, each contrasted against rest. Statistical maps are displayed at $p < 0.05$, FWE-corrected. B. Corresponding scalp distributions of Low Beta (Lβ) and High Beta (Hβ) power during each contraction phase, expressed as percentage change relative to baseline. One-sample tests against zero, FDR-corrected across electrodes separately for each phase and sub band, revealed widespread decreases in beta power during initiation and maintenance, whereas release showed a mixed pattern of decreases and increases across the scalp.

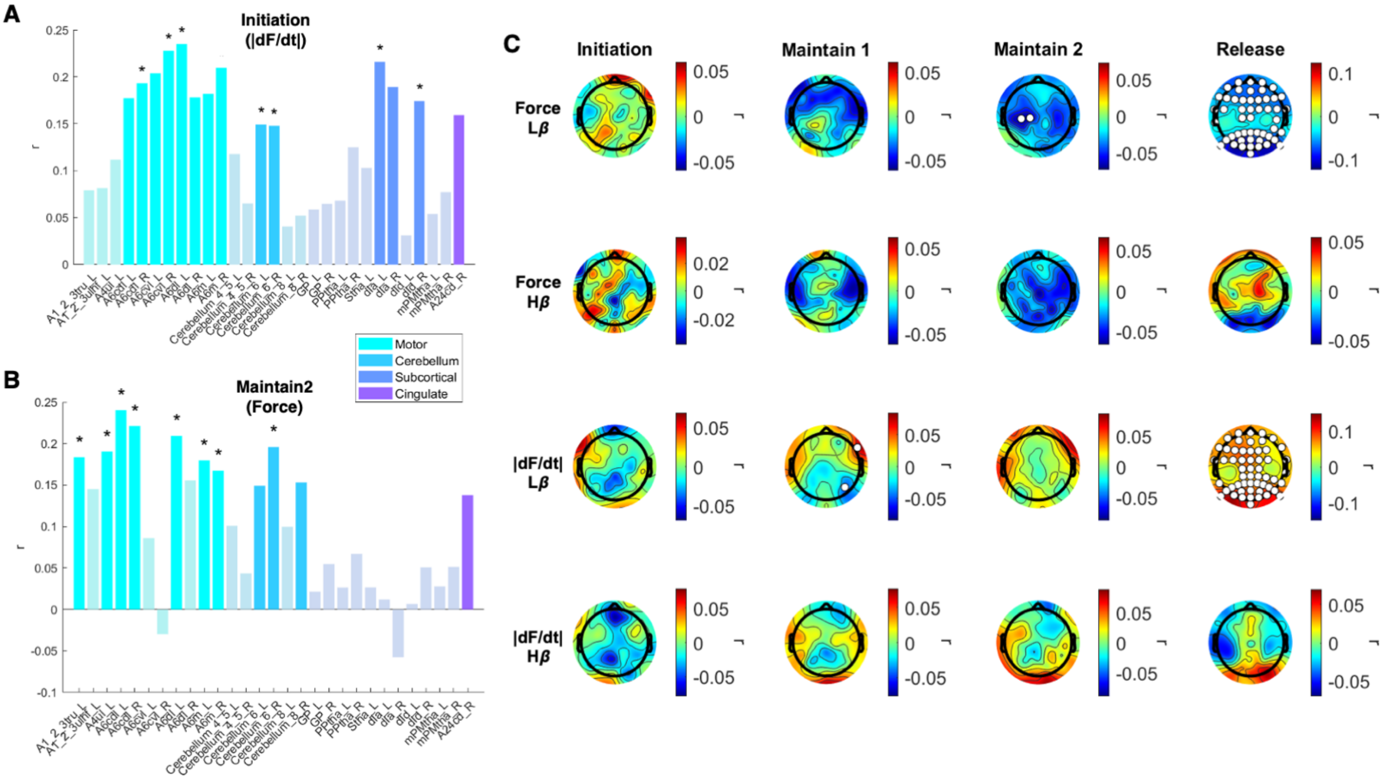


Figure S4: Relationships between neural activity and force dynamics across contraction phases.

A. Correlations between fMRI activation and $|dF/dt|$ during contraction initiation across regions identified by the force-derivative GLM. B. Correlations between fMRI activation and force amplitude during late maintenance (Maintain 2) across the same regions. Bars show Pearson correlation coefficients; Semi-transparent bars indicate non-significant effects; opaque bars indicate uncorrected significance ($p < 0.05$), with asterisks denoting effects surviving FDR correction ($p < 0.05$). C. Scalp distributions of Pearson correlations between Low Beta ($L\beta$) and High Beta ($H\beta$) power and force amplitude (top two rows) or $|dF/dt|$ (bottom two rows), shown separately for initiation, early maintenance (Maintain 1), late maintenance (Maintain 2), and release. White markers indicate significant correlations (FDR-corrected $p < 0.05$).

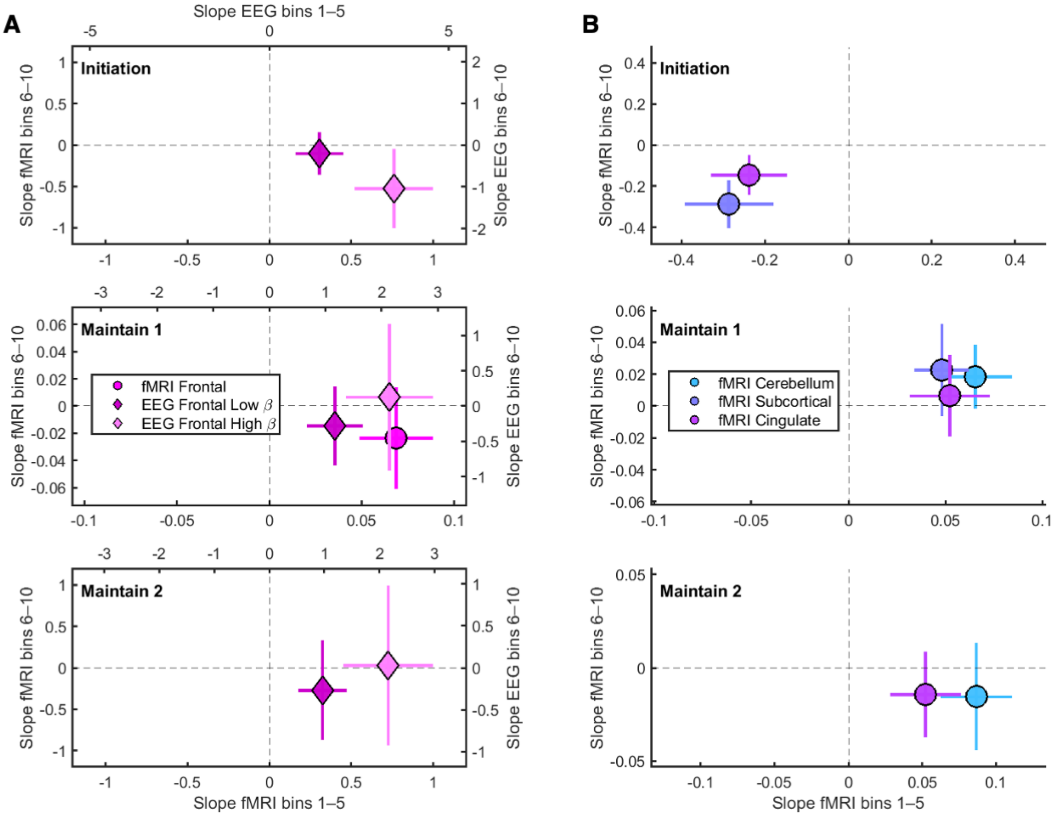


Figure S5: Neural activity across repeated contractions.

A. Linear slopes in fMRI activation and EEG beta power computed separately over the first (bins 1–5) and second (bins 6–10) halves of the task. For fMRI, linear slopes were computed for regions showing a significant effect in the ANOVA (see Methods for details), and only regions with at least one slope significantly different from zero were retained. For visualization, slopes were averaged across the retained frontal regions. For EEG, beta power was averaged across the frontal electrode cluster (F3, F4, F7, and F8), and slopes were computed directly from the resulting cluster-level signal. Axes are scaled independently for fMRI (lower and left axes) and EEG (upper and right axes). Error bars indicate the standard error of the mean (SEM) across participants. For fMRI, slope p-values were not further corrected for multiple comparisons, as analyses were restricted to regions identified from FWE-corrected statistical maps. EEG slope p-values were FDR-corrected separately for each contraction phase across the two frequency bands and two electrode clusters (motor and frontal); only the frontal cluster is shown here, with the motor cluster presented in the Figure 2. B. Same as A, but showing cerebellar, subcortical, and cingulate regions assessed with fMRI only.

**Supplementary Table S1.**

Brain regions showing significant activation associated with the absolute force derivative.

| Region | L/R | Peak F | MNI x | MNI y | MNI z | Voxels |
|---|---|---|---|---|---|---|
| Cerebellum lobule VI | R | 15.42 | 34 | −54 | −24 | 1411 |
| Cerebellum lobule VI | L | 14.75 | −34 | −50 | −28 | 1383 |
| Cerebellum lobule VIII | L | 11.16 | −26 | −70 | −52 | 447 |
| Cerebellum lobules IV–V | R | 11.16 | 26 | −48 | −22 | 605 |
| Primary motor cortex (A4ul) | L | 10.60 | −28 | −24 | 54 | 393 |
| Primary somatosensory cortex (A1/2/3tru) | L | 10.54 | −28 | −34 | 62 | 232 |
| Ventrolateral premotor cortex (A6cvl) | R | 10.23 | 58 | 6 | 26 | 240 |
| Primary somatosensory cortex (A1/2/3ulhf) | L | 10.15 | −40 | −24 | 60 | 240 |
| Cerebellum lobule VIII | R | 9.20 | 14 | −68 | −44 | 460 |
| Cerebellum lobules IV–V | L | 8.77 | −26 | −46 | −24 | 349 |
| Globus pallidus | R | 8.56 | 20 | −10 | −2 | 69 |
| Supplementary motor area (A6m) | R | 7.99 | 10 | −4 | 50 | 538 |
| Globus pallidus | L | 7.92 | −20 | −12 | −4 | 54 |
| Dorsolateral premotor cortex (A6cdl) | L | 7.87 | −34 | −6 | 62 | 398 |
| Supplementary motor area (A6m) | L | 7.41 | −2 | −8 | 60 | 413 |
| Medial premotor thalamus (mPMtha) | L | 7.40 | −20 | −14 | −2 | 47 |
| Dorsolateral premotor cortex (A6cdl) | R | 7.31 | 34 | −12 | 60 | 250 |
| Dorsal dysgranular insula (dId) | L | 7.14 | −38 | −2 | 16 | 51 |
| Ventrolateral premotor cortex (A6cvl) | L | 7.12 | −58 | 8 | 28 | 35 |
| Medial premotor thalamus (mPMtha) | R | 6.59 | 18 | −10 | 2 | 23 |
| Dorsolateral premotor cortex (A6dl) | L | 6.58 | −12 | −6 | 70 | 96 |
| Dorsal dysgranular insula (dId) | R | 6.41 | 42 | 0 | 10 | 62 |
| Dorsolateral premotor cortex (A6dl) | R | 6.30 | 30 | −4 | 64 | 94 |
| Dorsal anterior insula (dIa) | L | 6.18 | −28 | 24 | 8 | 40 |
| Posterior parietal thalamus (PPtha) | R | 6.05 | 16 | −22 | 16 | 37 |
| Midcingulate cortex (A24cd) | R | 5.86 | 6 | 0 | 46 | 83 |
| Posterior parietal thalamus (PPtha) | L | 5.81 | −22 | −30 | 14 | 61 |
| Dorsal anterior insula (dIa) | R | 5.74 | 34 | 22 | 8 | 42 |
| Subthalamic area (Stha) | L | 5.39 | −14 | −24 | 4 | 29 |

**Note.** Peak coordinates are reported in MNI space. Results are reported for regions showing significant activation associated with the HRF-convolved absolute force derivative (FWE-corrected, $p < 0.05$). L, left; R, right; MNI, Montreal Neurological Institute.

**Supplementary Table S2.**

Brain regions showing significant activation during contraction initiation relative to rest.

| Region | L/R | Peak F | MNI x | MNI y | MNI z | Voxels |
|---|---|---|---|---|---|---|
| Cerebellum lobule VIII | R | 9.01 | 24 | −60 | −48 | 507 |
| Cerebellum lobule VI | L | 8.98 | −38 | −54 | −26 | 871 |
| Cerebellum lobule VI | R | 8.45 | 28 | −62 | −18 | 1256 |
| Primary motor cortex (A4ul) | L | 7.89 | −32 | −18 | 66 | 210 |
| Dorsolateral premotor cortex (A6cdl) | L | 7.87 | −32 | −16 | 66 | 164 |
| Cerebellum lobules IV–V | R | 7.82 | 22 | −52 | −20 | 248 |
| Primary somatosensory cortex (A1/2/3ulhf) | L | 7.52 | −42 | −18 | 58 | 174 |
| Ventrolateral premotor cortex (A6cvl) | R | 7.41 | 54 | 8 | 30 | 341 |
| Ventrolateral premotor cortex (A6cvl) | L | 7.27 | −52 | 4 | 38 | 189 |
| Primary somatosensory cortex (A1/2/3tru) | L | 6.58 | −32 | −30 | 66 | 60 |
| Cerebellum lobule VIII | L | 6.27 | −20 | −74 | −50 | 215 |
| Dorsal anterior insula (dIa) | L | 6.05 | −26 | 24 | 8 | 37 |
| Supplementary motor area (A6m) | R | 5.57 | 4 | 0 | 60 | 145 |
| Dorsal anterior insula (dIa) | R | 5.48 | 30 | 24 | 4 | 26 |
| Supplementary motor area (A6m) | L | 5.37 | −6 | −8 | 58 | 80 |

**Note.** Peak coordinates are reported in MNI space. Results are reported for regions showing significant activation during contraction initiation relative to rest (FWE-corrected, $p < 0.05$). L, left; R, right; MNI, Montreal Neurological Institute.

**Supplementary Table S3.**

Brain regions showing significant activation during contraction release relative to rest.

| Region | L/R | Peak F | MNI x | MNI y | MNI z | Voxels |
|---|---|---|---|---|---|---|
| Primary motor cortex (A4ul) | L | 7.81 | −22 | −28 | 58 | 364 |
| Primary somatosensory cortex (A1/2/3tru) | L | 7.70 | −22 | −30 | 58 | 230 |
| Midcingulate cortex (A23c) | L | 6.98 | −10 | −18 | 46 | 52 |
| Primary motor cortex (A4ul) | R | 6.88 | 36 | −20 | 42 | 171 |
| Supplementary motor area (A6m) | L | 6.72 | −8 | −14 | 52 | 174 |
| Primary somatosensory cortex (A1/2/3ulhf) | R | 6.60 | 38 | −18 | 42 | 43 |
| Primary somatosensory cortex (A1/2/3ulhf) | L | 6.53 | −36 | −18 | 46 | 221 |
| Midcingulate cortex (A23c) | R | 6.47 | 10 | −16 | 46 | 42 |
| Supplementary motor area (A6m) | R | 6.46 | 10 | 0 | 44 | 213 |
| Primary somatosensory cortex (A1/2/3tru) | R | 6.39 | 28 | −30 | 56 | 60 |
| Midcingulate cortex (A24cd) | R | 6.29 | 10 | 4 | 40 | 58 |

**Note.** Peak coordinates are reported in MNI space. Results are reported for regions showing significant activation during contraction release relative to rest (FWE-corrected, $p < 0.05$). L, left; R, right; MNI, Montreal Neurological Institute.

**Supplementary Table S4.**

Brain regions showing a significant contraction-bin effect during initiation and follow-up linear trends across the task.

| Region | L/R | Peak F | MNI x | MNI y | MNI z | Voxels | S1-5 | *p* | S6-10 | *p* |
|---|---|---|---|---|---|---|---|---|---|---|
| Cerebellum lobule VI | L | 13.93 | −36 | −50 | −24 | 797 | −0.185 | .228 | −0.236 | .188 |
| Cerebellum lobule VI | R | 13.67 | 32 | −46 | −22 | 1171 | −0.173 | .315 | −0.135 | .505 |
| Primary somatosensory cortex (A1/2/3ulhf) | L | 13.54 | −42 | −18 | 54 | 210 | −0.124 | .307 | −0.115 | .293 |
| Ventrolateral premotor cortex (A6cvl) | R | 11.94 | 46 | 6 | 28 | 493 | −0.290 | .011 | −0.279 | .006 |
| Primary motor cortex (A4ul) | L | 11.59 | −38 | −22 | 54 | 248 | −0.030 | .819 | −0.110 | .372 |
| Cerebellum lobules IV–V | R | 11.58 | 30 | −44 | −20 | 244 | −0.073 | .588 | −0.212 | .130 |
| Dorsolateral premotor cortex (A6cdl) | L | 10.42 | −42 | −8 | 52 | 306 | −0.182 | .090 | −0.112 | .279 |
| Supplementary motor area (A6m) | L | 10.35 | −4 | −4 | 56 | 549 | −0.300 | .012 | −0.124 | .286 |
| Supplementary motor area (A6m) | R | 9.87 | 0 | −4 | 56 | 484 | −0.289 | .015 | −0.143 | .213 |
| Primary somatosensory cortex (A1/2/3tru) | L | 9.21 | −32 | −32 | 56 | 124 | 0.025 | .821 | −0.132 | .237 |
| Ventrolateral premotor cortex (A6cvl) | L | 8.88 | −54 | 4 | 36 | 373 | −0.253 | .026 | −0.234 | .018 |
| Dorsal anterior insula (dIa) | L | 8.21 | −30 | 22 | 8 | 100 | −0.292 | .005 | −0.224 | .058 |
| Midcingulate cortex (A24cd) | R | 7.54 | 2 | 0 | 48 | 191 | −0.237 | .096 | −0.187 | .104 |
| Cerebellum lobules IV–V | L | 7.54 | −30 | −42 | −24 | 20 | −0.196 | .110 | −0.234 | .099 |
| Midcingulate cortex (A24cd) | L | 7.35 | −4 | 0 | 46 | 200 | −0.252 | .077 | −0.199 | .106 |
| Dorsal anterior insula (dIa) | R | 7.10 | 34 | 24 | 6 | 102 | −0.290 | .007 | −0.324 | .016 |
| Cerebellum lobule VIII | R | 6.91 | 20 | −68 | −50 | 230 | −0.004 | .964 | −0.020 | .868 |
| Dorsolateral premotor cortex (A6dl) | L | 6.71 | −12 | −8 | 68 | 35 | −0.109 | .130 | −0.058 | .503 |
| Dorsolateral premotor cortex (A6dl) | R | 6.48 | 14 | 4 | 66 | 57 | −0.163 | .118 | −0.143 | .201 |
| Cerebellum lobule VIII | L | 5.90 | −20 | −74 | −50 | 51 | −0.111 | .231 | −0.100 | .306 |
| Dorsolateral premotor cortex (A6cdl) | R | 5.66 | 42 | −6 | 54 | 82 | −0.240 | .023 | −0.137 | .101 |
| Posterior midcingulate cortex (A23c) | L | 5.48 | −14 | −26 | 40 | 47 | −0.238 | .015 | −0.146 | .139 |
| Posterior parietal thalamus (PPtha) | R | 5.43 | 10 | −20 | 12 | 23 | −0.278 | .076 | −0.313 | .030 |

**Note.** Regions listed showed a significant contraction-bin effect in the phase-specific ANOVA (FWE-corrected, $p < 0.05$). Peak coordinates are reported in MNI space. Follow-up linear trends were tested separately over the first (bins 1–5) and second (bins 6–10) halves of the task. Reported p values for these linear trends are uncorrected. S, slope; L, left; R, right; MNI, Montreal Neurological Institute.

**Supplementary Table S5.**

Brain regions showing a significant contraction-bin effect during early maintenance and follow-up linear trends across the task.

| Region | L/R | Peak F | MNI x | MNI y | MNI z | Voxels | S1-5 | $p$ | S6-10 | $p$ |
|---|---|---|---|---|---|---|---|---|---|---|
| Cerebellum lobule VI | R | 17.74 | 8 | −70 | −10 | 72 | 0.074 | .065 | 0.047 | .226 |
| Cerebellum lobule VI | L | 17.68 | −8 | −68 | −8 | 231 | 0.068 | .051 | 0.050 | .151 |
| Cerebellum lobules IV–V | L | 16.45 | −8 | −64 | −6 | 522 | 0.064 | .021 | 0.006 | .829 |
| Cerebellum lobules IV–V | R | 15.30 | 12 | −50 | −4 | 187 | 0.059 | .073 | 0.013 | .627 |
| Primary somatosensory cortex (A1/2/3ulhf) | R | 14.60 | 38 | −28 | 60 | 575 | 0.052 | .034 | 0.020 | .348 |
| Primary motor cortex (A4ul) | R | 14.45 | 38 | −24 | 60 | 376 | 0.037 | .021 | 0.020 | .341 |
| Supplementary motor area (A6m) | L | 12.67 | −4 | 4 | 46 | 603 | 0.059 | .004 | 0.040 | .177 |
| Midcingulate cortex (A24cd) | L | 12.50 | −4 | 8 | 42 | 363 | 0.054 | .029 | 0.007 | .826 |
| Supplementary motor area (A6m) | R | 12.38 | 4 | −10 | 48 | 524 | 0.065 | .008 | 0.050 | .136 |
| Posterior midcingulate cortex (A23c) | R | 12.24 | 4 | −6 | 46 | 488 | 0.047 | .045 | 0.026 | .374 |
| Dorsolateral premotor cortex (A6cdl) | L | 12.21 | −16 | −12 | 66 | 433 | 0.044 | .004 | 0.019 | .344 |
| Primary somatosensory cortex (A1/2/3tru) | R | 12.13 | 32 | −30 | 64 | 192 | 0.040 | .020 | 0.007 | .720 |
| Dorsolateral premotor cortex (A6dl) | L | 12.08 | −18 | −10 | 64 | 308 | 0.034 | .011 | 0.029 | .086 |
| Dorsal granular insula (dIg) | L | 12.01 | −42 | −14 | 8 | 221 | 0.011 | .600 | −0.004 | .878 |
| Midcingulate cortex (A24cd) | R | 11.98 | 4 | −2 | 46 | 248 | 0.071 | .015 | 0.010 | .763 |
| Posterior midcingulate cortex (A23c) | L | 11.79 | −12 | −36 | 40 | 527 | 0.041 | .038 | 0.019 | .448 |
| Dorsal granular insula (dIg) | R | 11.51 | 40 | −16 | 14 | 139 | 0.014 | .500 | 0.017 | .594 |
| Primary somatosensory cortex (A1/2/3ulhf) | L | 10.83 | −58 | −10 | 28 | 403 | 0.042 | .073 | 0.016 | .437 |
| Dorsolateral premotor cortex (A6cdl) | R | 9.87 | 22 | −12 | 66 | 585 | 0.035 | .013 | 0.030 | .181 |
| Pregenual ACC (A32p) | R | 9.54 | 2 | 16 | 38 | 297 | 0.054 | .038 | −0.005 | .886 |
| Cerebellum lobule VIII | R | 9.20 | 16 | −56 | −54 | 51 | 0.077 | .003 | 0.035 | .162 |
| Primary somatosensory cortex (A1/2/3tru) | L | 9.06 | −28 | −40 | 58 | 247 | 0.055 | .001 | −0.003 | .892 |
| Pregenual ACC (A32p) | L | 8.94 | −4 | 20 | 30 | 257 | 0.058 | .009 | −0.006 | .806 |
| Dorsolateral premotor cortex (A6dl) | R | 8.92 | 20 | −6 | 64 | 136 | 0.026 | .050 | 0.033 | .109 |
| Medial prefrontal cortex (A9m) | L | 8.80 | −2 | 20 | 36 | 267 | 0.072 | $< .001$ | −0.021 | .551 |
| Rostroventral ACC (A24rv) | L | 8.61 | −4 | 12 | 30 | 92 | 0.033 | .097 | −0.012 | .614 |
| Posterior parietal thalamus (PPtha) | L | 8.58 | −10 | −18 | 10 | 141 | 0.052 | .006 | 0.019 | .498 |
| Subthalamic area (Stha) | R | 8.11 | 16 | −24 | 4 | 115 | 0.035 | .019 | 0.022 | .411 |
| Medial premotor thalamus (mPMtha) | R | 8.08 | 14 | −20 | 6 | 89 | 0.034 | .019 | 0.024 | .446 |
| Primary motor cortex (A4ul) | L | 8.06 | −16 | −22 | 66 | 183 | 0.054 | $< .001$ | −0.000 | .977 |
| Posterior parietal thalamus (PPtha) | R | 7.66 | 12 | −28 | −2 | 105 | 0.046 | .026 | 0.027 | .386 |
| Cerebellum lobule VIII | L | 7.57 | −16 | −56 | −54 | 58 | 0.055 | .002 | 0.015 | .439 |
| Medial prefrontal cortex (A9m) | R | 7.51 | 6 | 20 | 38 | 162 | 0.065 | .008 | −0.026 | .520 |
| Rostroventral ACC (A24rv) | R | 7.10 | 2 | 18 | 26 | 96 | 0.040 | .038 | −0.006 | .761 |
| Ventrolateral premotor cortex (A6cvl) | L | 6.74 | −56 | 4 | 14 | 109 | 0.047 | .028 | 0.007 | .773 |
| Nucleus accumbens | L | 6.66 | −22 | 6 | −10 | 57 | 0.072 | .003 | 0.012 | .691 |
| Subthalamic area (Stha) | L | 6.64 | −12 | −24 | 6 | 65 | 0.043 | .019 | 0.020 | .464 |
| Ventromedial putamen (vmPu) | L | 6.26 | −24 | 8 | −8 | 219 | 0.051 | .001 | 0.030 | .347 |
| Nucleus accumbens | R | 6.08 | 18 | 6 | −14 | 46 | 0.062 | .020 | −0.006 | .865 |
| Dorsal dysgranular insula (dId) | L | 6.08 | −38 | 0 | 0 | 260 | 0.002 | .934 | 0.016 | .504 |
| Globus pallidus | L | 5.37 | −18 | 6 | 4 | 92 | 0.046 | .002 | 0.037 | .274 |
| Ventromedial putamen (vmPu) | R | 4.98 | 16 | 10 | 0 | 53 | 0.048 | .010 | 0.035 | .325 |
| Dorsal anterior insula (dIa) | L | 4.97 | −40 | 14 | 0 | 25 | 0.012 | .676 | −0.009 | .795 |
| Dorsolateral putamen (dlPu) | L | 4.88 | −26 | 12 | −2 | 33 | 0.040 | .005 | 0.025 | .417 |

| Region | L/R | Peak F | MNI x | MNI y | MNI z | Voxels | S1-5 | $p$ | S6-10 | $p$ |
|---|---|---|---|---|---|---|---|---|---|---|
| Globus pallidus | R | 4.74 | 20 | 6 | 4 | 24 | 0.048 | .002 | 0.029 | .440 |

**Note.** Regions listed showed a significant contraction-bin effect in the phase-specific ANOVA (FWE-corrected, $p < 0.05$). Peak coordinates are reported in MNI space. Follow-up linear trends were tested separately over the first (bins 1–5) and second (bins 6–10) halves of the task. Reported p values for these linear trends are uncorrected. S, slope; L, left; R, right; MNI, Montreal Neurological Institute.

**Supplementary Table S6.**

Brain regions showing a significant contraction-bin effect during late maintenance and follow-up linear trends across the task.

| Region | L/R | Peak F | MNI x | MNI y | MNI z | Voxels | S1-5 | p | S6–10 | p |
|---|---|---|---|---|---|---|---|---|---|---|
| Cerebellum lobule VI | L | 21.22 | −8 | −68 | −8 | 325 | 0.083 | .009 | −0.031 | .379 |
| Cerebellum lobule VI | R | 19.50 | 8 | −70 | −10 | 102 | 0.097 | .017 | −0.031 | .463 |
| Cerebellum lobules IV–V | L | 19.18 | −8 | −64 | −6 | 461 | 0.033 | .109 | −0.055 | .090 |
| Cerebellum lobules IV–V | R | 14.66 | 8 | −60 | −4 | 142 | 0.026 | .357 | −0.048 | .229 |
| Primary somatosensory cortex (A1/2/3tru) | R | 12.45 | 24 | −40 | 64 | 148 | 0.060 | .006 | −0.020 | .301 |
| Primary somatosensory cortex (A1/2/3ulhf) | R | 10.99 | 38 | −28 | 60 | 422 | 0.069 | .008 | −0.002 | .936 |
| Cerebellum lobule VI | L | 10.95 | −32 | −76 | −20 | 39 | 0.084 | .137 | −0.006 | .927 |
| Primary motor cortex (A4ul) | R | 10.66 | 38 | −24 | 60 | 159 | 0.058 | .002 | 0.006 | .757 |
| Primary somatosensory cortex (A1/2/3tru) | L | 9.76 | −28 | −42 | 66 | 145 | 0.069 | <.001 | −0.011 | .647 |
| Dorsolateral premotor cortex (A6cdl) | L | 9.72 | −24 | −12 | 62 | 269 | 0.072 | <.001 | 0.037 | .080 |
| Dorsal granular insula (dIg) | R | 8.62 | 38 | −16 | 14 | 46 | 0.022 | .361 | −0.022 | .368 |
| Dorsolateral premotor cortex (A6dl) | L | 8.47 | −24 | −10 | 60 | 184 | 0.059 | .002 | 0.030 | .067 |
| Dorsolateral premotor cortex (A6cdl) | R | 8.23 | 22 | −12 | 66 | 260 | 0.054 | .004 | 0.026 | .163 |
| Primary somatosensory cortex (A1/2/3ulhf) | L | 7.25 | −58 | −10 | 28 | 206 | 0.062 | .006 | −0.009 | .713 |
| Midcingulate cortex (A24cd) | L | 7.15 | −2 | 10 | 38 | 310 | 0.059 | .044 | 0.009 | .771 |
| Cerebellum lobule VIII | R | 7.13 | 16 | −58 | −54 | 32 | 0.081 | <.001 | 0.016 | .487 |
| Posterior midcingulate cortex (A23c) | L | 7.07 | −12 | −36 | 40 | 88 | 0.048 | .048 | −0.036 | .158 |
| Supplementary motor area (A6m) | R | 6.84 | 6 | −12 | 48 | 114 | 0.070 | .008 | 0.034 | .180 |
| Midcingulate cortex (A24cd) | R | 6.71 | 2 | 10 | 38 | 190 | 0.076 | .026 | 0.020 | .561 |
| Posterior midcingulate cortex (A23c) | R | 6.61 | 4 | −12 | 46 | 262 | 0.054 | .030 | 0.012 | .552 |
| Dorsal granular insula (dIg) | L | 6.48 | −40 | −16 | 14 | 20 | 0.035 | .120 | −0.011 | .636 |
| Supplementary motor area (A6m) | L | 6.34 | −10 | −14 | 68 | 124 | 0.080 | .005 | 0.037 | .174 |
| Posterior midcingulate cortex (A23c) | L | 6.12 | −6 | −8 | 40 | 65 | 0.045 | .056 | 0.014 | .604 |
| Pregenual ACC (A32p) | R | 6.06 | 0 | 20 | 28 | 85 | 0.079 | .060 | −0.018 | .679 |
| Rostroventral ACC (A24rv) | L | 5.93 | −2 | 18 | 26 | 29 | 0.024 | .279 | −0.076 | .043 |
| Pregenual ACC (A32p) | L | 5.84 | −2 | 20 | 30 | 54 | 0.055 | .076 | −0.050 | .259 |
| Medial prefrontal cortex (A9m) | L | 5.62 | −2 | 20 | 36 | 25 | 0.070 | .054 | −0.028 | .472 |
| Primary motor cortex (A4ul) | L | 5.39 | −26 | −28 | 68 | 42 | 0.104 | <.001 | −0.009 | .733 |

**Note.** Regions listed showed a significant contraction-bin effect in the phase-specific ANOVA (FWE-corrected, $p < 0.05$). Peak coordinates are reported in MNI space. Follow-up linear trends were tested separately over the first (bins 1–5) and second (bins 6–10) halves of the task. Reported p values for these linear trends are uncorrected. S, slope; L, left; R, right; MNI, Montreal Neurological Institute.

**Supplementary Table S7.**

Brain regions showing significant increases in activation during late relative to early maintenance.

| Region | L/R | Peak F | MNI x | MNI y | MNI z | Voxels |
|---|---|---|---|---|---|---|
| Supplementary motor area (A6m) | L | 8.79 | −4 | −6 | 60 | 457 |
| Supplementary motor area (A6m) | R | 8.43 | 0 | −4 | 58 | 352 |
| Primary somatosensory cortex (A1/2/3ulhf) | L | 8.43 | −40 | −18 | 50 | 250 |
| Dorsolateral premotor cortex (A6cdl) | L | 8.42 | −44 | −8 | 50 | 170 |
| Ventrolateral premotor cortex (A6cvl) | L | 8.42 | −48 | 2 | 46 | 184 |
| Primary somatosensory cortex (A1/2/3tru) | L | 7.71 | −26 | −30 | 60 | 103 |
| Primary motor cortex (A4ul) | L | 7.46 | −26 | −28 | 60 | 269 |
| Midcingulate cortex (A24cd) | R | 6.93 | 6 | 4 | 46 | 60 |
| Lateral prefrontal cortex (A9l) | L | 6.67 | −10 | 54 | 40 | 59 |
| Primary motor cortex (A4ul) | R | 6.61 | 42 | −8 | 54 | 40 |
| Dorsolateral premotor cortex (A6cdl) | R | 6.58 | 42 | −6 | 54 | 80 |
| Dorsal granular insula (dIg) | L | 6.40 | −44 | −14 | 8 | 70 |
| Ventromedial putamen (vmPu) | L | 6.29 | −26 | 2 | −4 | 67 |
| Primary somatosensory cortex (A1/2/3ulhf) | R | 6.19 | 52 | −8 | 46 | 101 |
| Dorsolateral putamen (dlPu) | L | 6.19 | −28 | 0 | −6 | 89 |
| Ventrolateral premotor cortex (A6cvl) | L | 6.18 | −52 | 4 | 10 | 54 |
| Midcingulate cortex (A24cd) | L | 5.86 | −6 | 8 | 42 | 58 |
| Dorsal dysgranular insula (dId) | L | 5.75 | −44 | 12 | 0 | 24 |
| Ventrolateral premotor cortex (A6cvl) | R | 5.75 | 54 | 0 | 40 | 71 |
| Dorsal anterior insula (dIa) | L | 5.74 | −44 | 16 | −4 | 24 |
| Dorsolateral premotor cortex (A6dl) | L | 5.55 | −12 | −10 | 66 | 29 |
| Globus pallidus | L | 5.50 | −24 | 2 | 2 | 22 |

**Note.** Peak coordinates are reported in MNI space. Results are reported for regions showing significant increases in activation during late relative to early maintenance (FWE-corrected, $p < 0.05$). L, left; R, right; MNI, Montreal Neurological Institute.
